# Implementation of the core sequence of the synthetic CETCH cycle for CO_2_-fixation into *Escherichia coli* rescues cell wall-biosynthesis

**DOI:** 10.64898/2026.12.03.771130

**Authors:** Alberto Sánchez-Pascuala, Pascal Pfister, Iria Bernhardsgrütter, Rubén Delicado-Mateo, Max Borgosch, Nicole Paczia, Tobias J. Erb

**Affiliations:** Department of Biochemistry & Synthetic Metabolism, Max Planck Institute for Terrestrial Microbiology, Karl-von-Frisch-Str. 10, D-35043 Marburg, Germany; CarboCode Germany GmbH, Byk-Gulden-Str. 2, D-78467 Konstanz, Germany; Core Facility for Metabolomics and Small Molecule Mass Spectrometry, Max Planck Institute for Terrestrial Microbiology, Karl-von-Frisch-Str. 10, D-35043 Marburg, Germany; Center for Synthetic Microbiology (Synmikro), University of Marburg, Karl-von-Frisch-Str. 14, D-35043 Marburg, Germany; Microbes-for-Climate (M4C) Cluster of Excellence, Synmikro, Marburg

## Abstract

Synthetic biology has enabled the bottom-up design of artificial pathways for carbon dioxide (CO_2_)-fixation that surpass naturally evolved processes, such as photosynthesis. One prominent example is the crotonyl-coenzyme A (CoA)/ethylmalonyl-CoA/hydroxybutyryl-CoA (CETCH) cycle that has been realized and characterized *in vitro*, while its *in vivo* implementation has remained elusive, so far. In this study, we integrated the central reaction sequence of the CETCH cycle— that is nine out of thirteen enzyme activities, including the two essential carboxylation steps—into *Escherichia coli*. To that end, we divided the CETCH cycle into four metabolic modules and developed a genetic framework for the standardized assembly of these modules into expression units. Subsequently, we created succinyl-CoA auxotrophic *E. coli* strains that grow on glucose, but depend on CETCH cycle-dependent CO_2_-fixation for peptidoglycan-biosynthesis. We then successfully realized the central modules of the CETCH cycle through combination of externally introduced and endogenous enzyme activities. Metabolomics and ^13^C-labeling demonstrate functional carbon capture through the CETCH sequence, marking an essential step forward towards realizing new-to-nature CO_2_-fixation *in vivo*.

## Introduction

Synthetic biology aims at engineering novel biological functions. This includes the development of novel enzymes and pathways to realize “new-to-nature” metabolism^1^. One example is synthetic CO_2_-fixation pathways that aim at overcoming the intrinsic limitations of natural CO_2_-assimilation pathways, such as the Calvin-Benson-Bassham (CBB) cycle of photosynthesis^2,3^. The CBB cycle is energetically and kinetically limited due to the cycle’s CO_2_-capturing reaction that is catalyzed by ribulose-1,5-bisphosphate carboxylase/oxygenase (Rubisco). Rubisco is a notoriously slow and promiscuous catalyst that accepts O_2_ as side substrate^4,5^, which causes the phenomenon of photorespiration, an energy-demanding process that releases previously fixed carbon, decreasing photosynthetic yield by up to 30%.

The fundamental shortcoming of photosynthetic CO_2_-fixation has inspired the development of alternative CO_2_-capturing pathways^2^, pivoting from Rubisco and the CBB cycle into designs that apparently were never evolved by nature^3^. In these efforts, new-to-nature pathways that are based on the family of enoyl-CoA carboxylases/reductases (ECRs) have been identified as highly promising designs. ECRs surpass the catalytic efficiency of Rubisco by up to one order of magnitude and show exquisite specificity for CO_2_ in the presence of O_2_^6^. Several pathways have been designed around ECRs, including the HOPAC, the THETA, the srGPS/MCG and the CETCH cycle (for crotonyl-coenzyme A (CoA)/ethylmalonyl-CoA/hydroxybutyryl-CoA cycle)^3,7–9^. Many of these synthetic pathways have been reconstructed *in vitro* and were further improved and optimized through various methods (*e.g.*, machine learning^10^). However, their successful *in vivo* implementation remains still pending.

One particular challenge of *in vivo*-implementation is the successful integration of novel enzyme reactions into the native genetic and metabolic networks of cells. The introduction of multiple orthogonal reactions *in vivo* can trigger unintended crosstalk between the novel pathway and native metabolism, promote formation and accumulation of toxic intermediates that interfere with native metabolism, and vice versa, cause interference of endogenous enzymes with the function of the newly introduced metabolic network. This challenge increases with the number of newly added steps, pathway complexity, and the degree of network integration required. Even for the *in vivo* transplantation of naturally existing, less orthogonal CO_2_-fixation pathways into *Escherichia coli* and other single cell organisms, this has already proven a considerable challenge^11–14^. For highly orthogonal, multi-step designs, such as the synthetic THETA cycle, these efforts were even more complicated^8^.

However, significant progress has been made recently by implementation of synthetic CO_2_-fixation cycles (or parts thereof) through modularization^8,15,16^. In these approaches, the synthetic pathway is introduced in a stepwise fashion by dividing it into so-called modules that each provide the host with a growth benefit, so that the host can only grow in the presence of an active module. In this study, we build upon these efforts by establishing the central reaction sequence of the CETCH cycle in *E. coli*. To that end, we first created a standardized framework for the assembly of CETCH cycle modules that are compatible with widely used cloning standards. We then constructed a highly sensitive *E*. *coli* selection strain that is auxotrophic for succinyl-CoA and that depends on the activity of exogenously introduced metabolic modules for peptidoglycan-biosynthesis, and thus growth. Using this strain, we successfully realized the central reaction sequence of the CETCH cycle (*i.e.*, nine out of thirteen enzyme activities, including both carbon fixation steps) in *E. coli*, by heterologously expressing CETCH cycle modules and leveraging the endogenous metabolic network of *E. coli*. We demonstrate activity of the CETCH reactions *in vivo* and confirm functionality through biochemical methods, metabolomics and isotopic labeling strategies. Overall, our work establishes synthetic CO_2_-fixation for cell wall-biosynthesis in *E. coli*, marking a first step towards realizing a completely CETCH-dependent autotrophic *E. coli*.

## Results

### Separation of the CETCH cycle into pathway modules and their genetic standardization

We first separated the CETCH cycle into four metabolic pathway modules, which we sought to use to reconstruct the cycle in a stepwise fashion in *E. coli* (Fig. 1a). Module 1 encompasses five reactions, starting from mesaconyl-CoA and yielding glyoxylate and propionyl-CoA, which is carboxylated and further converted into succinyl-CoA, an essential tricarboxylic acid (TCA) cycle intermediate in *E. coli*. Module 2 starts from crotonyl-CoA and extends module 1 by four additional reactions, including the reductive carboxylation of crotonyl-CoA into ethylmalonyl-CoA. Module 3 extends to 4-hydroxybutyrate, and module 4 adds two more reactions to potentially close the full cycle.

**Figure 1:**
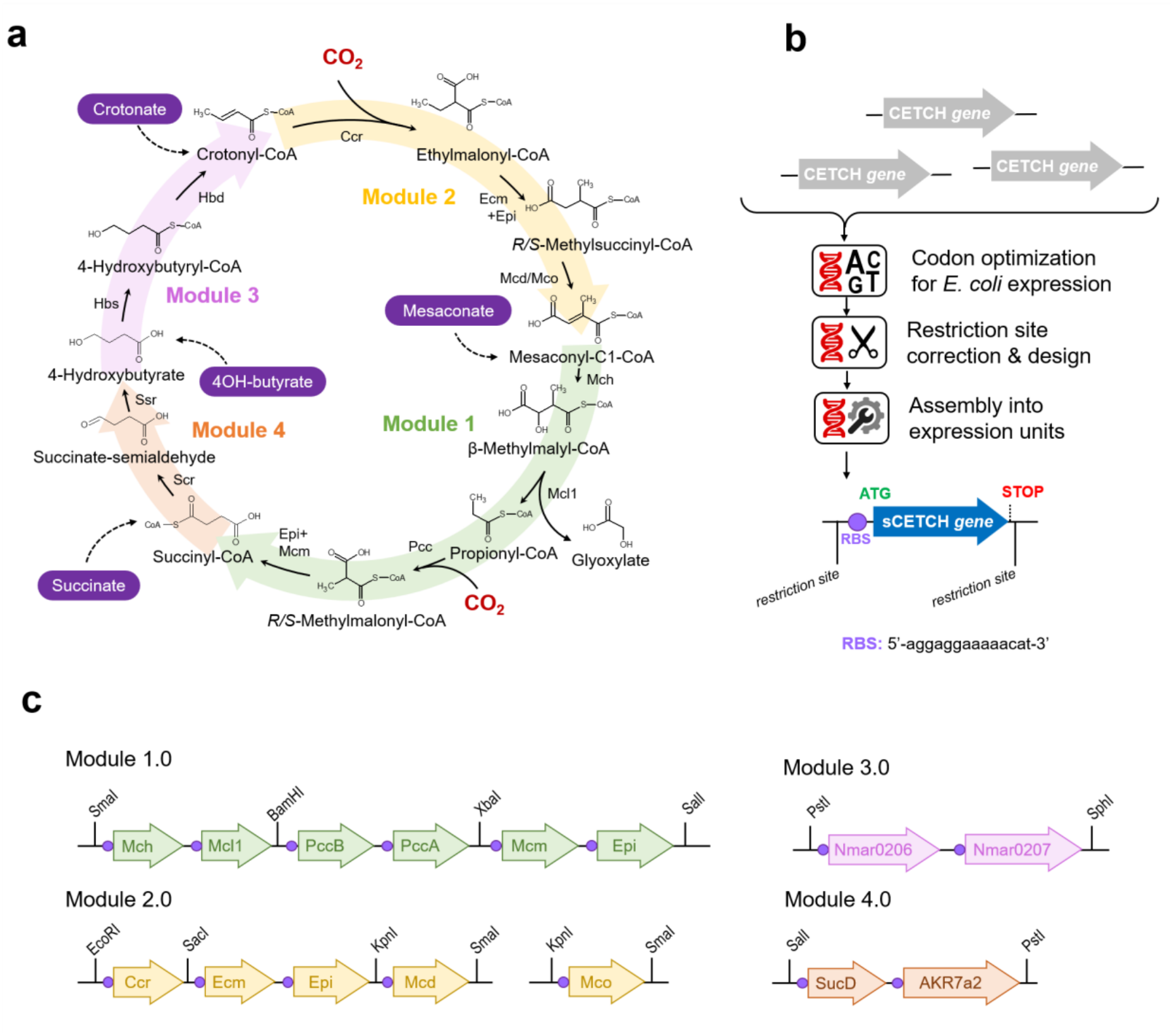
Development of four metabolic CETCH modules and their genetic standardization. **a)** Schematic representation of the CETCH cycle variant used for the development of the four metabolic modules. The four metabolic modules are marked in different colors. Potential feeding metabolites into the different modules are shown in purple boxes. **b)** Workflow for the standardization of the CETCH cycle (sCETCH). Single-plasmid constructs used for *in vitro* reconstruction are adapted to the SEVA standard for the convenient, modular assembly of multi-gene expression units. **c)** Genetic topology of the modules used in this project derived from the sCETCH system. Flanking restriction sites for operon assembly using the SEVA-polylinker system are shown. Abbreviations: Ccr, crotonyl-CoA carboxylase/reductase; Ecm, ethylmalonyl-CoA mutase; Epi, epimerase; Mcd, methylsuccinyl-CoA dehydrogenase; Mco, methylsuccinyl-CoA oxidase; Mch, mesaconyl-CoA hydratase; Mcl1, β-methylmalyl-CoA lyase; Pcc, propionyl-CoA carboxylase; Mcm, methylmalonyl-CoA mutase; Scr / SucD, succinyl-CoA reductase (note that SucD is different from the eponymous succinyl-CoA synthetase subunit SucD of *E. coli*); Ssr / AKR7a2, succinic semialdehyde reductase; Hbs / Nmar0206, 4-hydroxybutyryl-CoA synthetase; and Hbd / Nmar0207, 4-hydroxybutyryl-CoA dehydratase.

To assemble the genes of the CETCH cycle into functional expression units, we decided to use the Standard European Vector Architecture (SEVA)^17^, which is compatible with a wide range of standard-adopter systems (*e.g.*, transposon-based systems^18^), and shows high transferability across diverse microorganisms^19^. We codon optimized all genes of the CETCH cycle for *E. coli* and removed any restriction sites incompatible with the SEVA and MoClo systems^20^ to create a standardized set of CETCH cycle open reading frames (sCETCH). All open reading frames (ORFs) were started by a canonical ATG start codon and terminated by a canonical TAA stop codon (Fig. 1b).

For the assembly of the ORFs into functional expression units, we added a synthetic ribosome binding site (RBS) upstream of each ORF and added flanking restriction sites compatible with polylinkers of the SEVA system after a maximum of two ORFs (Fig. 1c). This modular design was used throughout this work and facilitated the assembly of larger operon structures, while allowing for flexible adaptations and reorganization of modules throughout the project. The complete collection of sequences developed in this work for the sCETCH system was deposited at GenBank (National Institutes of Health – USA; accession numbers [PZ302728], [PZ302729], [PZ302730], [PZ302731] and [PZ302732]).

### Development of a succinyl-CoA auxotrophic E. coli strain for in vivo evaluation of CETCH modules

As host organism for the implementation of the CETCH cycle we decided to use *E. coli* K-12 BW25113^21^, which is metabolically and genetically well-characterized^22–24^. Note that the central reaction sequence of the CETCH cycle, starting from carboxylation of crotonyl-CoA into ethylmalonyl-CoA, is notoriously difficult to establish in *E. coli*^25^. This is because multiple metabolites downstream of crotonyl-CoA are non-native to *E. coli*, which requires a sequence of heterologously expressed genes before functional growth coupling can be reached. One of the first downstream metabolites that is shared between the CETCH cycle and native *E. coli* metabolism is succinyl-CoA. In *E. coli*, succinyl-CoA is an essential metabolite in the TCA cycle, but only required in small amounts for the biosynthesis of the amino acids lysine and methionine^26^, as well as diaminopimelic acid (DAP), a precursor for peptidoglycan formation^27^. We thus sought to exploit succinyl-CoA as auxotrophic marker and designed a highly sensitive succinyl-CoA selection scheme based on the conversion of crotonyl-CoA into succinyl-CoA (Fig. 2a).

**Figure 2:**
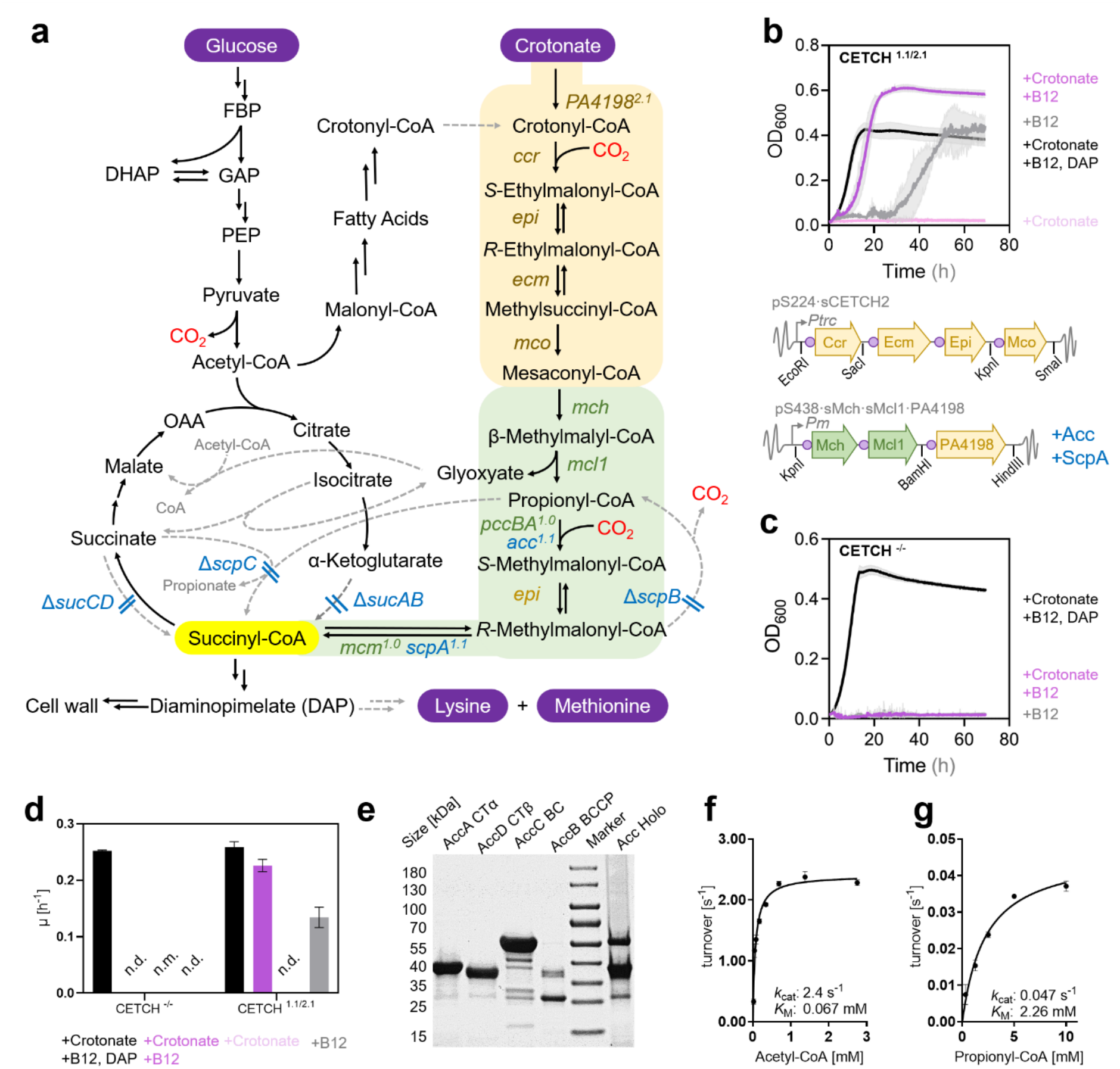
Functional reconstruction of module 1 + 2 enables growth of the *E. coli* succinyl-CoA auxotroph (SCAaux) under selective conditions. **a)** Schemes of the native metabolic network of the SCAaux strain in combination with CETCH module 1 (shaded in green) and module 2 (shaded in yellow). Native *E. coli* genes, as well as gene deletions introduced in the SCAaux strain are labeled in blue. Heterologous genes introduced are labeled in green (module 1) and yellow (module 2), respectively. Superscript 1.0 and 1.1 indicate the different use of genes between the original module 1 (1.0) and the modified module 1 (1.1) of the CETCH cycle, respectively. Superscript 2.1 indicates genes introduced in the modified module 2 of the CETCH cycle. Feeding carbon sources are shown in purple boxes, metabolites under selection are shown in yellow boxes, respectively. **b)** Growth phenotype of the SCAaux strains carrying modified modules 1.1 + 2.1. Cells were grown in M9 minimal medium with glucose, supplemented with antibiotics Km and Sp, transcriptional inducers IPTG and 3-*m*Bz, amino acids lysine and methionine, as well as biotin. Crotonate, DAP and vitamin B_12_ were varied, as detailed in the figure legend. Each data point represents the mean optical density at 600 nm (OD_600_) of three independent experiments. Shaded areas show the standard deviation between independent experiments. **c)** Growth phenotype of the SCAaux carrying empty plasmids pSEVA224 and pSEVA438. **d)** Specific growth rates (μ), calculated from the exponential growth phases shown in panels b) and c). µ is given as mean values ± standard deviations for each growth condition. n.d., not detected; n.m., not measured. **e)** Production and purification of *E. col*i acetyl-CoA carboxylase (AccABCD) complex, which consists of 4 proteins, a biotin carboxylase (AccC, BC), catalyzing the ATP-dependent carboxylation of the biotin cofactor, which is covalently attached to the biotin carboxyl carrier protein (AccB, BCCP). The carboxyltransferase (AccAD, CTαβ) facilitates the transfer of the carboxyl group from carboxybiotin to acetyl-CoA, yielding malonyl-CoA. **f)** Michaelis-Menten plot of the Acc complex for acetyl-CoA carboxylation. **g)** Michaelis-Menten plot of the Acc complex for propionyl-CoA carboxylation.

To isolate succinyl-CoA from the metabolic network of *E. coli*, while maintaining functionality of the TCA cycle, we deleted the genes encoding α-ketoglutarate dehydrogenase *sucAB* (BW25113_0726, BW25113_0727) and succinyl-CoA synthetase *sucCD* (BW25113_0728, BW25113_0729) with a single, scarless Cas9-assisted recombineering event (note of caution: the SucD subunit of succinyl-CoA synthetase is different from the eponymous succinyl-CoA reductase SucD used in the CETCH cycle). In parallel, we deleted propionyl-CoA:succinate CoA transferase (*scpC*) that forms succinyl-CoA from succinate and propionyl-CoA (or other acyl-CoA esters) and thus could potentially break auxotrophy, as well as methylmalonyl-CoA decarboxylase (*scpB*) to avoid decarboxylation of methylmalonyl-CoA into propionyl-CoA (Fig. 2a). Both genes were deleted in a single deletion event targeting *scpB* (BW25113_2919)– *scpC* (BW25113_2920), following the approach above. The resulting genome sequences from both deletions are provided in the supplementary material (SucABCD_up_down_flanks.gb and ScpBC_up_down_flanks.gb). In line with earlier reports^28^, the resulting succinyl-CoA auxotroph (SCAaux) strain showed no growth on minimal medium with glucose, while auxotrophy could be alleviated by addition of DAP. We additionally supplied lysine and methionine to the medium, which constrained succinyl-CoA auxotrophy to cell wall biosynthesis and improved growth behavior of the SCAaux selection strain.

### Combining native and heterologous CETCH carboxylation activities enables growth of the succinyl-CoA auxotroph

Next, we aimed at reconstructing the sequence of the CETCH cycle in a stepwise fashion in our selection strain. To that end, we sought to introduce modules 1 and 2 from the sCETCH system into the SCAaux strain to allow the conversion of crotonyl-CoA, an intermediate in *E. coli* fatty acid degradation, into succinyl-CoA^29^ (Fig. 2a). However, while the *pccB*-*pccA* expression unit of module 1.0, encoding propionyl-CoA carboxylase, could be manipulated and propagated in various *E. coli* cloning strains (*e*.*g*., *E. coli* DH5α), all efforts to mobilize the expression unit into SCAaux resulted in failed transformations or mutations (*i*.*e*., the *pccB* gene was several times disrupted by the endogenous IS4 transposable element (SI Fig. 1)). This finding is in line with previous studies that also had observed negative effects, when propionyl-CoA carboxylase genes were heterologously expressed in *E. coli*^30^. Thus, we developed a modified module 1 (module 1.1), in which we omitted *pccAB* and capitalized endogenous acetyl-CoA carboxylase of *E. coli* that was described to accept propionyl-CoA in other organisms^31^. Additionally, to lower the number of external genes to be introduced, we relied on endogenous methylmalonyl-CoA mutase of *E. coli*^32^, which is encoded by the *scpA* gene.

Unexpectedly, transplantation of module 1.1 + 2.0 into SCAaux did not lead to immediate growth on selective medium (*i.e.*, glucose-based M9 medium). We speculated that the endogenous pool of crotonyl-CoA was insufficient to sustain growth. Thus, we decided to introduce an additional accessory enzyme with crotonyl-CoA ligase activity and use crotonate co-feeding during selection. To that end, we sought to develop a modified module 2 (module 2.1), in which we employed PA4198 from *Pseudomonas aeruginosa* PAO1 that exhibits short-chain fatty acid-CoA ligase activity with crotonate^33^.

We reassembled the expression units of modules 1.1 and 2.1 as polycistronic operons on the low-copy backbones of pSEVA224 (*oriV*, RK2) and pSEVA438 (*oriV*, pBBR1) and placed them under control of the IPTG-inducible *lacI^q^*-*Ptrc*, as well as the benzoate/*m*-toluate-responsive *XylS*-*Pm* system. This resulted in plasmids pS224·sCETCH2 and pS438·sMch·sMcl1·PA4198. When transformed with these plasmids, the resulting strain named CETCH^1.1/2.1^ grew under selective conditions (*i.e.*, glucose M9 medium supplied with lysine and methionine), when provided with 5% CO_2_, vitamin B_12_ and 10 mM crotonate (Fig. 2b & d). In contrast, the negative control—that is SCAaux transformed with empty plasmids pSEVA224 and pSEVA438 (CETCH^-/-^)—did not grow, unless DAP was provided, confirming tight selection (Fig. 2c & d). Growth of CETCH^1.1/2.1^ was strictly dependent on the addition of vitamin B_12_, which is essential for ethylmalonyl-CoA mutase and methylmalonyl-CoA mutase, indicating a functional CETCH reaction sequence.

Interestingly, however, absence of externally added crotonate resulted (still) in slow growth of CETCH^1.1/2.1^, but only after prolonged time (Fig. 2b), likely due to some endogenous production of crotonyl-CoA and/or propionyl-CoA from increased fatty acid turnover, which has been described in the literature, especially under growth arrest and stress^34–36^. This was later confirmed by metabolomics experiments, which indeed showed crotonyl-CoA and propionyl-CoA in the SCAaux strain (see below, Fig. 3c). Altogether, these experiments suggested that the CETCH^1.1/2.1^ strain possessed a functional CETCH reaction sequence that was composed of externally introduced and endogenous reactions of *E. coli*, in particular the carboxylation of propionyl-CoA into methylmalonyl-CoA, probably catalyzed by native acetyl-CoA carboxylase of *E. coli* (AccABCD), as well as the conversion of methylmalonyl-CoA into succinyl-CoA, through native methylmalonyl-CoA mutase (ScpA), highlighting the hybrid nature of the implemented CETCH pathway.

**Figure 3:**
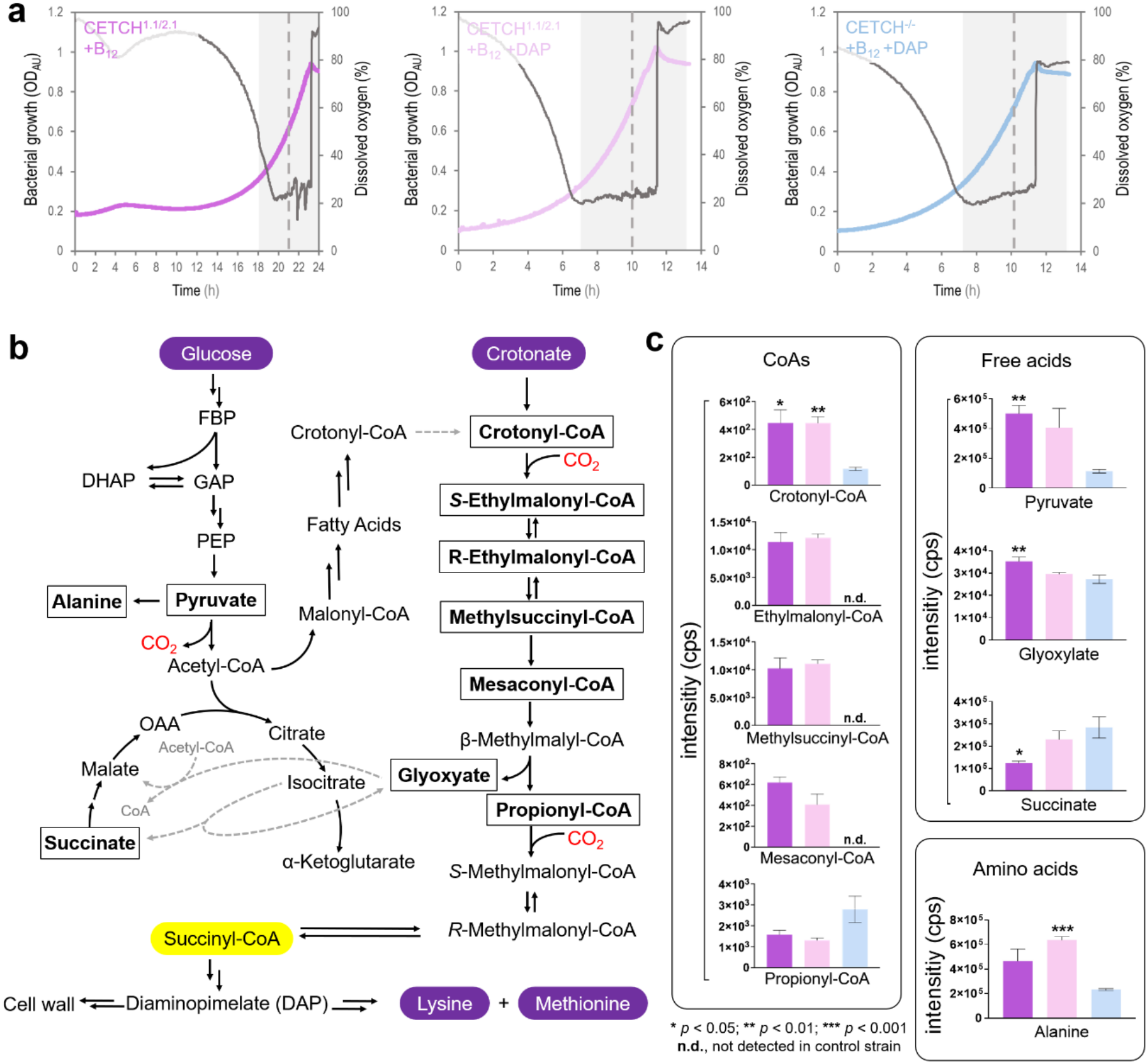
Metabolomics analysis of the SCAaux strains confirms presence of key metabolites of CETCH. **a)** Strains carrying functional CETCH modules (CETCH^1.1/2.1^) or empty plasmids (CETCH^-/-^) were cultured on M9 glucose medium in a bioreactor system at 37°C, pH = 7, with 20% oxygen and 5% CO_2_. The medium was supplemented with 10 mM crotonate, antibiotics Km and Sp, transcriptional inducers IPTG and 3-mBz, amino acids lysine and methionine, vitamin B_12_, biotin, and DAP (non-selective conditions) or without DAP (selective conditions), respectively. Gray-shaded area represents the sampling period followed during the experiment. The optical density of cultures is given in arbitrary units (OD_AU_). **b)** Metabolic network of the engineered *E. coli* strain expressing modules 1.1 + 2.1. Metabolites highlighted in boxes were detected *via* LC-MS/MS and are shown in panel c. **c)** Relative abundance of intracellular metabolites, as determined *via* LC-MS/MS at timepoint t = 3 hours (mid-exponential phase), indicated by the dashed line in panel a. Each bar represents the mean value ± standard deviation of triplicate technical replicates processed in parallel from a single bioreactor culture. Statistical significance was assessed by two-sided Welch’s t-test comparing each CETCH^1.1/2.1^ strain condition against the CETCH^-/-^ control; * *p* < 0.05; ** *p* < 0.01; *** *p* < 0.001. n.d., not detected in control strain. Dynamic profiles for all metabolites in panel c across the course of the bioreactor cultivation, as well as additional metabolites not shown in panel c are presented in SI Fig. 2.

### Acetyl-CoA carboxylase from E. coli has promiscuous propionyl-CoA carboxylase activity

Having assumed that native acetyl-CoA carboxylase of *E. coli* would also accept propionyl-CoA as substrate, we sought to confirm this hypothesis biochemically. The *E. coli* acetyl-CoA carboxylase complex is encoded by four different genes (*accABCD*) and composed of two catalytic subunits, biotin carboxylase (BC, *accC*) and carboxyltransferase (CT, *accAD*), as well as one biotin carboxyl carrier protein (BCCP, *accB*)^37^ (Fig. 2e-g). To study acetyl-CoA carboxylase *in vitro*, we produced AccA, AccC, and AccD as individual proteins with polyhistidine tag (His_6_-tag), while His_6_-tagged AccB was co-produced with biotin ligase *birA* from *Methylorubrum extorquens*^38^ (Fig. 2e). Purified proteins were mixed in stoichiometric ratios, and the reconstituted complex was kinetically characterized (Fig. 2f & g, Table 1). Acetyl-CoA carboxylase had an apparent *K_M_* for acetyl-CoA of 0.07 mM and a *k_cat_* of 2.4 s⁻¹, resulting in a catalytic efficiency of 3.4 × 10^4^ M^-1^s^-1^, which is in agreement with previously reported results^39,40^. With propionyl-CoA, the enzyme showed an apparent *K_M_* of 2.25 mM and a *k_cat_* of 0.05 s⁻¹, resulting in a catalytic efficiency of 2.2 × 10^1^ M^-1^s^-1^. Altogether, these experiments showed a ∼0.1% relative activity of acetyl-CoA carboxylase with propionyl-CoA *in vitro*. However, this catalytic efficiency seems to be sufficient for functional CO_2_-fixation via the CETCH cycle sequence *in vivo* and satisfy the requirements of the succinyl-CoA auxotroph.

**Table 1:** kinetic parameters of acetyl-CoA carboxylase from *E. coli*.

| **Substrate** | **app. K<sub>M</sub> [mM]** | **k<sub>cat</sub> [s<sup>-1</sup>]** | **k<sub>cat</sub>/K<sub>M</sub> [M<sup>-1</sup>s<sup>-1</sup>]** |
|---|---|---|---|
| Acetyl-CoA | 0.07± 0.01 | 2.40 ± 0.06 | 3.4 × 10<sup>4</sup> |
| Propionyl-CoA | 2.25 ± 0.30 | 0.05 ± 0.00 | 2.2 × 10<sup>1</sup> |

### Metabolomics confirms presence of key metabolites of the CETCH cycle

Building on the growth data presented above, the *in vitro* corroboration of native propionyl-CoA carboxylase activity in *E. coli*, and supporting evidence for the activity of individual pathway components (Table SI 1), we used metabolomics to confirm activity of CETCH modules 1.1 + 2.1 *in vivo*. We cultivated CETCH^1.1/2.1^ and CETCH^-/-^ (*i.e.*, SCAaux strain carrying empty plasmids, supplemented by DAP) in bioreactors and collected samples throughout the exponential growth phase (Fig. 3a).

In these experiments, we detected the key metabolites of the CETCH cycle, ethylmalonyl-CoA, methylsuccinyl-CoA, and mesaconyl-CoA, exclusively in CETCH^1.1/2.1^ samples (Fig. 3b), confirming functional implementation of the CETCH reaction sequence in this strain (Fig. 3c, SI Fig. 2a). In addition, we also assessed other relevant CoA esters. While crotonyl-CoA could be detected in all strains (likely from endogenous fatty acid metabolism), the crotonyl-CoA pool was strongly increased in CETCH^1.1/2.1^, which is in line with the presence of an additional crotonyl-CoA ligase in this strain. Propionyl-CoA was detected in CETCH^1.1/2.1^, but also in CETCH^-/-^, where it was likely formed through degradation of methionine (and other branched amino acids) *via* 2-ketobutyrate^41,42^. Altogether, this data confirmed presence of the CETCH reaction sequence in CETCH^1.1/2.1^ and suggested that succinyl-CoA was derived from externally fed crotonate in this strain, which we later corroborated with specific isotopic labeling experiments (see below).

Regarding the intracellular abundance of canonical amino acids (SI Fig. 2c), we did not observe notable differences between the different strains, except for asparagine and glutamine, whose levels were slightly increased in CETCH^1.1/2.1^. Alanine, which is derived through transamination of pyruvate, was also increased in CETCH^1.1/2.1^, which is in line with increased pyruvate pools that we observed in this strain (see below).

Focusing on organic acids (Fig. 3c, SI Fig. 2b), glyoxylate was detected in all strains and appeared slightly increased in CETCH^1.1/2.1^ cells without DAP feeding. While glyoxylate is a direct product of the CETCH cycle, note that this compound has multiple origins and fates in *E. coli*. It can be formed and consumed through an array of different reactions in native metabolism, including isocitrate lyase (isocitrate ↔ glyoxylate + succinate), 2-methylisocitrate lyase (methylisocitrate ↔ succinate + pyruvate) and/or malate synthase (acetyl-CoA + glyoxylate → malate + CoA). Succinate, on the other hand, appeared slightly decreased in CETCH^1.1/2.1^ cells without DAP feeding, potentially caused by increased isocitrate lyase and/or 2-methylisocitrate lyase activity, decreased (spontaneous) hydrolysis of succinyl-CoA, or DAP degradation. The only other notable difference we observed were increased pools of pyruvate (Fig. 3c) and lactate (SI Fig. 2b) in CETCH^1.1/2.1^ samples, which we ascribed to more complex changes in central carbon metabolism caused by interruption of the TCA cycle in combination with CETCH cycle activity (*e.g.*, altered pools of free CoA and CoA esters, TCA metabolites). In summary, our metabolomics data confirmed formation of all CETCH-specific CoA-based metabolites in cells expressing CETCH modules 1.1 + 2.1 and showed additional direct and indirect effects onto the native CoA-esters, amino acid and organic acid pools of *E. coli*.

### ^13^C labeling shows CO_2_-incorporation through the central carboxylation steps of CETCH

Finally, we utilized dynamic ^13^C-labeling to directly confirm and trace CO_2_-incorporation through the CETCH sequence in CETCH^1.1/2.1^ strains. First, we used uniformly labeled D-glucose-^13^C_6_ as main carbon source and wanted to follow dilution (*i.e.*, loss) of ^13^C-label through introduction of non-labeled CO_2_ (^12^CO_2_) *via* carboxylation reactions of the CETCH cycle. However, in these experiments, the majority of metabolite pools showed no or little difference between the CETCH^1.1/2.1^ strains and the CETCH^-/-^ control, indicating that elevated intracellular ^13^CO_2_ levels, generated from ^13^C-glucose metabolism, effectively masked (any) label dilution. Only succinate showed some enrichment of non-labeled carbon in CETCH^1.1/2.1^ (SI Fig. 3b), which is in line with some incorporation of non-labeled CO_2_ into succinyl-CoA (and thus succinate). Taken together, these results rendered tracing the loss of ^13^C-label an unsuitable strategy for validation of CETCH activity.

Thus, we switched to a ^13^C-label incorporation strategy using ^13^CO_2_-labeling experiments. For these, we conducted cultivations in bench-top bioreactors under highly controlled conditions (Fig. 4a). We monitored biomass formation, and switched gas supply to synthetic air (20% O_2_ and 80% N_2_) supplementing with 5% ^13^C-CO_2_ after one third of the final OD was reached during exponential growth. To remove any remaining dissolved unlabeled CO_2_ (^12^CO_2_), we flushed the bioreactor with 100% N_2_ until ^12^CO_2_ (and subsequently DO) reached 0% before gassing with synthetic air plus ^13^C-CO_2_, which only marginally affected cellular growth due to temporal O_2_ depletion (Fig. 4b).

**Figure 4:**
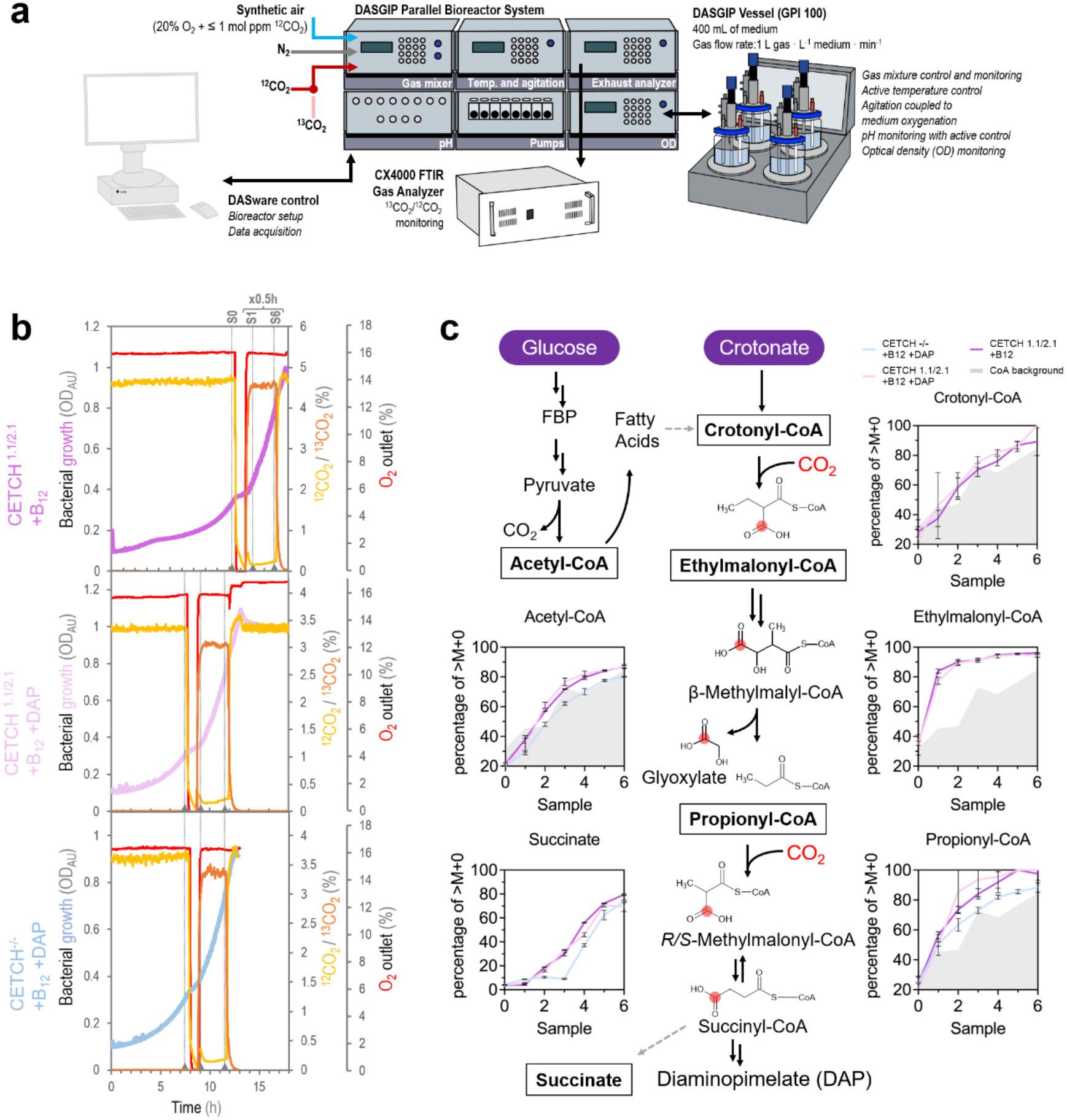
^13^C-based labeling to follow ^13^CO_2_ incorporation into SCAaux strains. **a)** Technical setup for ^13^CO_2_ labeling. **b)** Bioreactor data for the three cultures used for the ^13^C-labeling: CETCH^1.1/2.1^ with and without DAP, and the CETCH^-/-^ control (+DAP). Cultures were grown on M9 medium in a bioreactor system at 37°C, pH = 7, with 20% oxygen and 5% CO_2_. The medium was supplemented with 10 mM crotonate, antibiotics Km and Sp, transcriptional inducers IPTG and 3-mBz, amino acids lysine and methionine, vitamin B_12_, biotin, and DAP (non-selective conditions) or without DAP (selective conditions), respectively. The optical density of cultures is given in arbitrary units (OD_AU_). After the first sample was taken at time 0 (S0), the bioreactor was purged with 100% N_2_, and the gas mixture was exchanged to 20% O_2_ and 5% ^13^CO_2_. Samples were collected every 0.5 h once the gas concentrations of O_2_ and ^13^CO_2_ had stabilized again, as shown in the figure. **c)** Relative isotopic enrichment of intracellular CoA metabolites was determined *via* HRES LC-MS/MS. Metabolite identity was determined based on mass-to-charge ratio and retention time compared to chemically pure standards. Natural isotope abundance correction was performed as described in Materials and Methods. When applicable, each bar represents the mean value ± standard deviation of triplicate technical replicates processed in parallel from a single bioreactor culture. The gray-shaded area represents the mean percentage of >M+0 across all strains and conditions throughout the experiment (CoA background), reflecting the baseline ^13^CO_2_ incorporation common to all strains. Metabolites not shown in this figure are presented in SI Fig. 3 and SI Fig. 4 (regarding the labeling with D-glucose-^13^C_6_). Statistical significance for selected metabolites at sample point 3 is shown in SI Fig. 3d.

In these experiments, we noticed a background incorporation of ^13^CO_2_ through native *E. coli* metabolism into different metabolites, including free CoA (and other CoA esters, Fig. 4c). This ^13^C-label likely stems from the ATP moiety of CoA that is synthesized by incorporation of CO_2_ into inosine 5’-monophosphate (IMP) through PurK^43,44^, as well as from the D-pantothenic moiety that is synthesized from oxaloacetate *via* carboxylation of PEP. This leads to a steady increase of ^13^C-label in CoA over time, which we observed for all strains (this background label of CoA is shown as gray shades for all CoA esters in Fig. 4c).

However, compared to this background labeling of CoA, ethylmalonyl-CoA, the key metabolite of the CETCH cycle, showed additional increase in ^13^C-label (with a maximum difference of ∼43% increment), which is consistent with direct incorporation of ^13^CO_2_ through crotonyl-CoA carboxylase/reductase (Fig. 4c). This finding was further substantiated through fragmentation analysis that showed specific introduction of the additional ^13^C-label into the organic moiety of ethylmalonyl-CoA (SI Fig. 3e). In contrast, we neither observe additional ^13^C-label in acetyl-CoA, and crotonyl-CoA, that are upstream of ethylmalonyl-CoA, nor propionyl-CoA, which is downstream of ethylmalonyl-CoA. However, this is expected, because after the malyl-CoA/β-methylmalyl-CoA lyase (Mcl1) reaction, the ^13^CO_2_ label is not be retained in the propionate moiety of the CoA ester, but in glyoxylate^45^. Altogether, these experiments directly confirmed ^13^CO_2_ fixation of CETCH *in vivo*.

For amino acids and most organic acids, we did not observe significant differences in ^13^C-labeling patterns between CETCH^1.1/2.1^ and CETCH^-/-^, which is expected and consistent with the fact that CETCH activity is relatively low and isolated from the rest of central carbon metabolism in SCAaux (SI Fig. 3). One exception was succinate, which is more directly related to CETCH module activity and can be derived from spontaneous hydrolysis of succinyl-CoA *in vivo*. Succinate showed a slightly higher specific label in CETCH^1.1/2.1^ in the first hours after switch to ^13^CO_2_ feeding, indicating conversion of crotonyl-CoA into propionyl-CoA, which picks up label from ^13^CO_2_, is further converted into labeled succinyl-CoA, and subsequently into free succinate. In summary, these labeling experiments confirmed activity of CETCH modules 1 + 2 *in vivo*, demonstrating successful implementation and operation of the central reaction sequence of the CETCH cycle in *E. coli*.

## Discussion

In this study, we successfully established the main reaction sequence of the CETCH pathway, including its two central CO_2_-fixation steps, *in vivo*. This was achieved by dissecting the CETCH cycle into different metabolic modules, assembling these into expression units, and moving them into a highly sensitive succinyl-CoA selection strain of *E. coli*. The newly introduced CETCH sequence was functional and able to rescue succinyl-CoA auxotrophy by enabling the CO_2_-dependent biosynthesis of peptidoglycan.

Critically, our study demonstrates that implementing a complex metabolic route such as the CETCH cycle *in vivo* is not merely a matter of transferring a large set of genes. Each heterologously expressed enzyme carries a potential risk of interfering with the native metabolism of *E. coli*^46^. We show that such deleterious interactions can be mitigated by exploiting enzymatic (side) activities that already exist in the host cytoplasm. In our case, propionyl-CoA carboxylation—unattainable through heterologous expression—was successfully realized by harnessing the promiscuous activity of native *E. coli* acetyl-CoA carboxylase. These results highlight that implementation strategies must always consider the interplay between newly introduced reactions and the inherent catalytic flexibility of the host.

Our succinyl-CoA auxotroph expands the growing collection of biosensors for synthetic pathways^47^, and enables a much more sensitive selection for ECR-based CO_2_-fixation compared with earlier, unsuccessful efforts (*e.g.*, during implementation of the THETA cycle^8^). Collectively, these strains provide valuable starting points for adaptive laboratory evolution (ALE) experiments, and machine-learning-guided efforts aimed at optimizing the integration of newly introduced pathways with native metabolism^48,49^. Building on the successful demonstration of the core sequence of the CETCH cycle in E. coli, future efforts can now leverage these resources and focus on achieving deeper metabolic integration of the pathway—for example, through direct utilization of the endogenous crotonyl-CoA pool—with the ultimate goal of establishing a fully autotrophic E. coli strain based on the CETCH cycle.

## Acknowledgments

This work was supported by the Max Planck Society and a VolkswagenStiftung grant (“BRILLIANCE”), granted to T.J.E. We thank J. Zarzycki, P. Gerlinger and C. Diehl for scientific discussions. We thank Dr. Stephan Noack (Forschungszentrum Jülich) for kindly lending the CX4000 FTIR Gas Analyzer (Gasmet Technologies Oy, Vantaa, Finland).

## Author contributions

A.S.-P., N.P., and T.J.E. contributed equally to conceptualizing the work. A.S.-P., P.P. and T.J.E. contributed to drafting the manuscript. In addition, A.S.-P. conceived the work, managed all approaches employed throughout the project, and supervised M.B. and R.D.-M. A.S.-P. designed and implemented the genetic standardization of all sCETCH modules, as well as the assembly of the operons used in this work. A.S.-P. carried out growth characterization and medium optimization for all experiments. I.B. carried out the deletions that led to the generation of the SCAaux strain. A.S.-P., P.P. and R.D.-M. designed and performed the cloning necessary for the purification of the Acc subunits, and P.P. carried out the *in vitro* protein assembly and enzymatic characterization. A.S.-P. and N.P. designed, optimized, and performed bioreactor experiments for sample collection for metabolomics, with M.B. assisting in the sampling. N.P. carried out all metabolomics quantifications, with A.S.-P. collaborating in data analysis. All authors have read, revised, and approved the final manuscript.

## Materials and Methods

### Bacterial strains, plasmids, and culture conditions

The bacterial strains used in this study are listed in Table 2. *E*. *coli* cultures were incubated at 37 °C unless otherwise specified. For propagation and construction of plasmids, *E*. *coli* strains CC118 and DH5α λpir were grown in lysogeny broth (LB) medium (Green and Sambrook, 2012^50^). For the characterization of bacterial growth and sampling for metabolomics, cells were grown with rotatory shaking at 170 r.p.m. in 250-mL Erlenmeyer flasks filled with 50 mL of M9 minimal medium, containing M9 salts (12.8 g L^-1^ Na_2_HPO_4_•7H_2_O, 3 g L^-1^ KH_2_PO_4_, 0.5 g L^-1^ NaCl, 1 g L^-1^ NH_4_Cl), 2 mM MgSO_4_ and 0.1 mM CaCl_2_. Unless otherwise specified, the basic composition of M9 minimal medium was supplemented with trace metals (13.5 mg L^-1^ MnCl_2_•4H_2_O, 1.05 mg L^-1^ ZnSO_4_•7H_2_O, 0.1 mg L^-1^ CoCl_2_•6H_2_O, 0.1 mg L^-1^ CuCl_2_•2H_2_O, 0.1 mg L^-1^ H_3_BO_3_, 0.5 mg L^-1^ NiCl_2_•6H_2_O, 0.5 mg L^-1^ Na_2_MoO_4_•2H_2_O, and 0.5 mg L^-1^ Na_2_SeO_3_•5H_2_O), iron as FeSO_4_•7 H_2_O 50 µM in combination with citric acid 100 µM to ensure solubility, biotin 1 µg mL^-1^, lysine 0.5 mM, methionine 0.5 mM, kanamycin (Km) 50 µg mL^-1^, spectinomycin (Sp) 50 µg mL^-1^, isopropyl β-d-1-thiogalactopyranoside (IPTG) 0.5 mM and 3-methylbenzoate (3-*m*Bz) 0.5 mM. Glucose and CO_2_ were supplied as carbon sources at concentrations of 20 mM and 5% respectively, either uniformly labeled with ^13^C or in their natural unlabeled forms. During the experiments, the addition and exclusion of crotonate 10 mM (to feed or deprive the CETCH cycle activities), vitamin B_12_ 1 µM (to activate the mutase enzyme activities), and diaminopimelic acid (DAP) 100 µM (to support the growth of the succinyl-CoA auxotrophic strain) were systematically explored. In order to adapt the cells to grow on glucose from rich LB medium, pre-inocula were prepared with a few isolated colonies picked from LB medium plates. Pre-inocula were grown overnight (approximately 12 h; except for heavily engineered strains with lower growth rates, which were cultured for 24-36 h) in 10 mL of M9 glucose minimal medium supplemented with all previously described compounds, using 50-mL Erlenmeyer flasks. These cultures were then used to inoculate working cultures to an optical density at 600 nm (OD_600_) of approximately 0.05. To remove any compounds that could interfere with the specific growth conditions tested in each experiment, inocula were washed prior to the experimental phase using M9 minimal medium containing only M9 salts, glucose, MgSO_4_, and CaCl_2_, at the concentrations described above. In the case of solid culture media, the composition was the same of the corresponding liquid media with the addition of 15 g L^−1^ of agar. OD_600_ was monitored over time using a BioTek Synergy H1 Multimode Reader (Agilent Technologies, Inc., Santa Clara, CA, USA) in Nunc™ MicroWell™ 96-well flat-bottom microplates (Nunclon Delta-Treated, Thermo Fisher Scientific Inc., Waltham, MA, USA) at approximately 13.5-minute intervals. These measurements were used for growth characterization and determination of specific growth rates. Growth rates were determined individually for each culture by identifying the linear region of the ln(OD_600_) as a function of time. A minimum of 15 consecutive time points were included in each fit, and goodness of fit was confirmed by the coefficient of determination (R^2^) of the linear regression, with values consistently exceeding 0.95 across all cultures. The specific growth rate (μ, h^-1^) was calculated as the slope of ln(OD_600_) over time. For long-term preservation, bacteria were frozen in LB medium containing 20% (v/v) glycerol and kept at -80 °C.

**Table 2.**
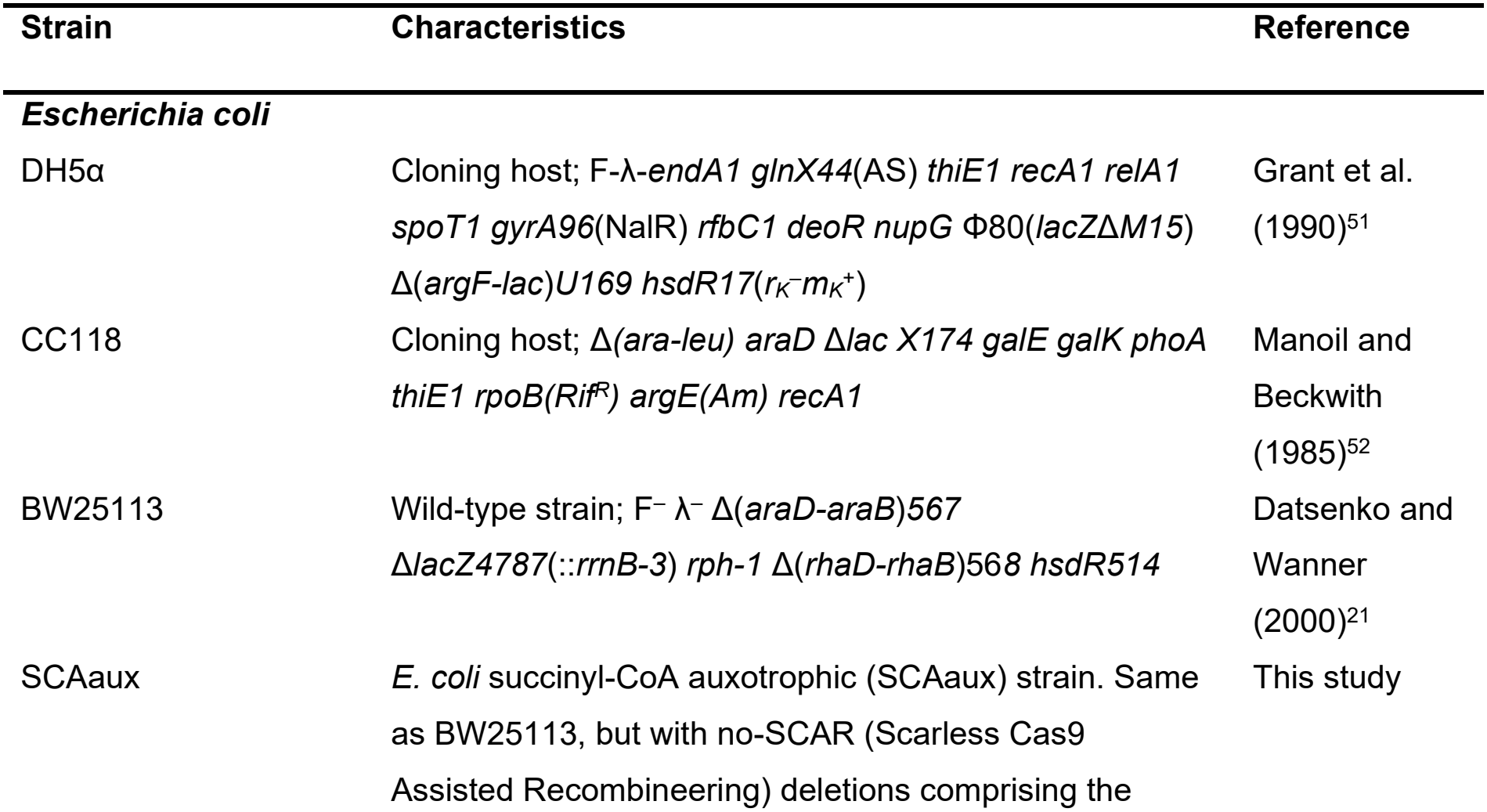
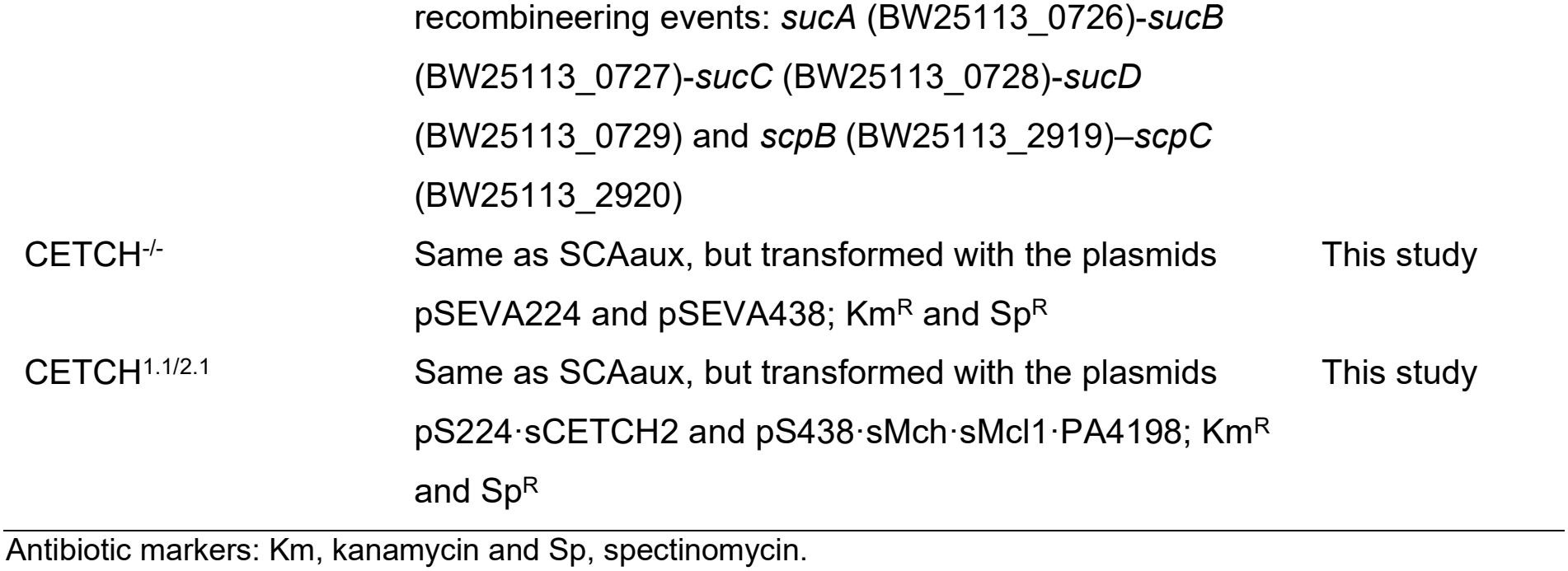
Bacterial strains used in this study.

### DNA manipulation, construction of mutant strains and assembly of synthetic pathways

The plasmids and oligonucleotides used in this study are listed in Tables 3 and Table SI 2, respectively. DNA manipulations were carried out following routine laboratory techniques (Green and Sambrook, 2012^50^). Plasmid DNA purification was done with the QIAprep Spin Miniprep kit (Qiagen Inc., Valencia, CA, USA) according to the manufacturer’s instructions. Restriction and DNA modification enzymes were purchased from Thermo Fisher Scientific (Waltham, MA, USA). Synthetic oligonucleotides were ordered from Eurofins Scientific (Luxembourg City, Luxembourg). Isolated colonies from fresh LB plates were used as the starting material for colony polymerase chain reaction (PCR) amplifications to check for the presence of plasmids or gene deletions. PCR products were purified with the NucleoSpin Extract II kit (Macherey-Nagel, Düren, Germany). Agarose gel visualization was possible with the use of GelStick Touch apparatus (INTAS Science Imaging Instruments GmbH, Göttingen, Germany). DNA sequencing (Microsynth, Balgach, Switzerland) was used to verify all constructs.

Deletions were carried out in *E. coli* strains following the protocol described by Reisch and Prather (2015)^53^ (Δ*sucABCD* and Δ*scpBC*); the strains, plasmids, and oligonucleotides used for this purpose are listed in Tables 2, 3, and SI 2, respectively. PCR reactions conducted in this study were performed using Q5 High-Fidelity DNA Polymerase (New England BioLabs, Ipswich, MA, USA) when the integrity of the amplified DNA sequence was critical, and DreamTaq DNA Polymerase (Thermo Fisher Scientific, Waltham, MA, USA) for routine screening of constructs and cloning. Transformation of *E. coli* strains was carried out either (i) chemically, with the RbCl_2_ method to obtain competent cells (Green and Sambrook, 2012^50^), or (ii) by electroporation as described by Datsenko and Wanner (2000)^21^. All electroporations were performed in a Gene Pulser/Pulse Controller (Bio-Rad Corp., Hercules, CA, USA) system configured at 2.5 kV, 25 μF, and 200 Ω.

**Table 3.**
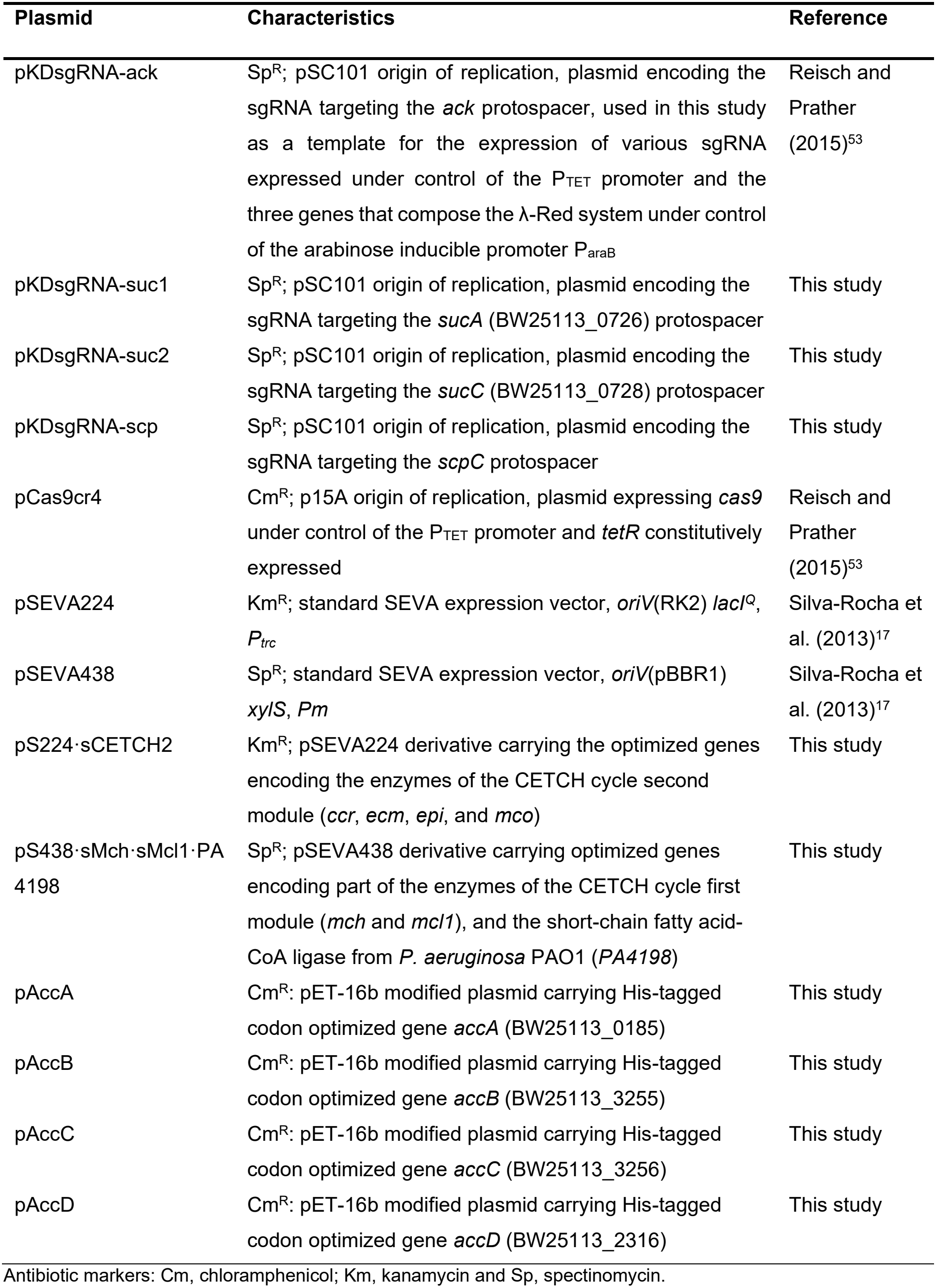
Plasmids used in this study.

### In silico prediction of gene function and use of online databases

The function of genes under study has been explored *in silico* using curated genome databases. The web resources used in this study were the MicroScope platform available at http://www.genoscope.cns.fr/agc/microscope (Vallenet et al., 2017^54^) and the EcoCyc database available at https://ecocyc.org/ (Moore et al., 2024^55^).

### Gene expression and Protein Purification

The expression plasmids (pAccA, pAccB, pAccC and pAccD) encoding His-tagged subunits of *E.coli* Acc were used for protein production (Table 3). The plasmids were designed considering optimal codon usage of *E. coli*. Each plasmid was transformed into *E*. *coli* BL21 DE3, grown in 2 L Terrific Broth for 24 h at 25 °C without induction. The *bccP* gene was coexpressed with *birA,* the biotin ligase of *M. extorquens* (plasmid JZ152), as this is a BirA homolog, that does not suppress biotin biosynthesis. The cells were harvested at 4 °C and 8000g and re-suspended in a threefold volume (3 mL per 1 g of cells) of loading buffer (50 mM HEPES/KOH pH 7.8, 150 mM NaCl). The cells were lysed using an LM10 microfluidizer (H10Z chamber, Microfluidics, Westwood, MA) at 18 000 psi and kept on ice for downstream purification. The unwanted denatured proteins were removed by centrifugation at 4 °C and 100 000g for 1 h. The cell extract was filtered (0.4 μm syringe filter), and each subunit was purified by nickel affinity chromatography (elution buffer 50 mM HEPES/KOH, pH 7.8, 150 mM NaCl, 500 mM imidazole) using a 1 mL HisTrap FF column (Cytiva, Freiburg, Germany). Afterward, the eluate was desalted in low-salt buffer (50 mM HEPES/KOH, pH 7.8, 50 mM NaCl). The purity of the subunits was checked by SDS-PAGE. Protein concentrations were determined using a NanoDrop (Thermo Fisher Scientific, Waltham, MA, USA).

### Spectrophotometric Enzyme Assay

Functional Acc complex was reconstituted *in vitro* by using fixed amounts of Bccp subunit and a 2 fold molar excess of the other subunits. The molar concentration of Bccp was used to determine the amount of catalytic centers.

To examine the activity of the carboxylation of acetyl-CoA or propionyl-CoA, a spectrophotometric assay in conjugation with pyruvate kinase and Lactate dehydrogenase was performed. To conduct the measurements, 300 μL assay volume (200 mM HEPES/KOH, pH25 °C 8.0, 0.5 - 2.5 µM Acc, 400 µM NADH, 3 mM ATP, 3 mM PEP, 50 mM KHCO_3_, 7 mM MgCl_2_, 10 U PK/LDH and varying concentrations of acetyl-CoA/propionyl-CoA) was incubated at 37 °C, and change in absorbance at 365 nm was monitored over time. The reaction was started with the substrate (ranging from 20 to 5 500 μM for acetyl-CoA and 19 to 10 000 μM for propionyl-CoA).

### Configuration and operating parameters of bioreactors for endometabolomics

Bacterial cultures used to obtain samples for endometabolomic analysis were grown in batch mode using the DASGIP Parallel Bioreactor System (Eppendorf SE, Hamburg, Germany). The workflow was managed using the software included by default with the equipment, DASware Control. The modular configuration of the system for our experiments included a gas mixer, temperature and agitation controller, exhaust analyzer, pH monitoring unit associated with pumps to maintain a pH value of 7, and an optical density (OD) monitoring unit (Fig. 4a). Bacterial cultures were carried out in a set of DASGIP Vessels (GPI 100) containing 400 mL of medium, into which the gas mixture was injected at a constant gas flow of 1 L gas · L^-1^ medium · min^-1^. The gas mixture aimed for a CO_2_ concentration of 5% based on synthetic air (20% O_2_ + ≤ 1 mol ppm ^12^CO_2_). The temperature control was set to maintain a constant temperature of 37 °C. Prior to cell inoculation, the reactor was sparged with gas directly into the medium for one hour, after which the dissolved oxygen concentration was set to 100%. During exponential cell growth, when this value dropped below 20%, the agitation controller increased the stirring speed to prevent anoxic conditions. The pH was monitored throughout the process and controlled by automatic pumping of 2 M NaOH and 2 M HCl solutions to maintain values close to 7.

The basic reactor configuration was adapted to perform the experiments using ^13^CO_2_ (364592, Merck KGaA, Darmstadt, Germany) (Fig. 4a). The gas outlet from the exhaust analyzer was connected in tandem to a CX4000 FTIR Gas Analyzer (Gasmet Technologies Oy, Vantaa, Finland), allowing the monitoring of ^13^CO_2_. When the cultures reached the desired growth phase, the gas mixer replaced the synthetic air and 5% CO_2_ mixture with 100% N_2_, continuing this process until no CO_2_ could be detected in the reactor outlet without labeling. Subsequently, the ^12^CO_2_ inlet was replaced with ^13^CO_2_, restoring the initial gas mixture conditions. Sampling from the bioreactor was resumed once the ^13^CO_2_ readings stabilized around 5%.

### Sample preparation for endometabolomic analysis

Cells were harvested from the bioreactor, prioritizing rapid quenching. Prior to extraction, the OD_600_ of the culture was measured to calculate the final extraction volume, and sets of three 15 mL Falcon tubes (allowing for technical replication of the extraction process) were prepared, each containing 9 mL of quenching solution (60% MeOH, v/v). The tubes were cooled at -80 °C for 48 h and subsequently transferred to ice before the extraction procedure. Once the quenching solution transitioned from solid to amorphous-liquid state (while being kept on ice at all times), 3 mL of sample were added, and the tubes were gently inverted to perform quenching, resulting in a final volume of 12 mL. The tubes were immediately centrifuged at 10,000 g for 10 min in a pre-cooled centrifuge (-10 °C) equipped with a fixed-angle rotor. The supernatant was discarded, and the pellet containing the quenched cells was used for metabolite extraction.

Employing the OD_600_ as a normalization factor, the amount of extraction fluid required for each pellet was calculated proportionally to the cell concentration (200 µL of extraction fluid per mL of sample and unit of OD_600_). An equal volume of chloroform pre-cooled to -20 °C was added to the extraction mix. The composition of the extraction fluid was 50% (v/v) MeOH (LC-MS grade) and 50% TE buffer at pH 7.0 (10 mM TRIZMA, 1 mM EDTA), pre-cooled to -20 °C. In short intervals and while keeping the temperature low using an ice bath, the pellets were resuspended by vortexing after the addition of the extraction fluid and chloroform. Once the cell pellets were fully resuspended, they were gently incubated on a shaker at -20 °C for 2 h.

Subsequently, the samples were centrifuged for phase separation in a centrifuge equipped with a fixed-angle rotor at maximum speed for 10 min at -10 °C. The upper phase, containing the metabolites of interest, was extracted using a syringe. Immediately thereafter, the extract was filtered through a 0.20 μm PTFE syringe filter. After this, the samples were ready for endometabolomic analysis.

### Endometabolomic analysis

Quantitative determination of intracellular metabolite abundance, as well as relative fractional contribution of isotopic labeling, was performed using LC-MS/MS. Dependent on the chemical properties of the analytical target group, three different types of gradient chromatography were used, namely reversed-phase chromatography at low pH for free acids, reversed-phase chromatography at high pH for CoA-esters, and zwitterionic hydrophilic interaction chromatography at low pH for amino acids.

Chromatographic separation was performed on an Agilent Infinity II 1290 in all cases, and buffer conditions, flow rates, temperatures and injection volumes are given in Table SI 3.

For quantitative determination, an Agilent 6495 QQQ mass spectrometer was used, performing multi-reaction monitoring (MRM). Ionization and compound-specific MS parameters were optimized for each target analyte and are given in Table SI 4 and Table SI 6. Compounds were identified based on their mass transition and retention time compared to standards. Chromatograms were integrated using MassHunter software (Agilent, Santa Clara, CA, USA). Relative abundance was determined based on the peak area.

For the analysis of isotopically labeled metabolites, an Agilent 6546 QTOF mass spectrometer was used in full scan mode. Ionization parameters were similar to the targeted analysis and are given in Table SI 5 and Table SI 6. Compounds were identified based on their mass-to-charge ratio, isotopic pattern and retention time compared to standards. Chromatograms were integrated using MassHunter software (Agilent, Santa Clara, CA, USA). Relative abundance was determined based on the peak area.

### Endometabolomic data processing

Mass isotopologue distributions were corrected for naturally occurring isotope abundance using IsoCor v2.2.4, a Python-based tool for isotope correction of mass spectrometry labeling data ^56^. Corrections were performed separately for each experiment (^13^CO_2_ and U-^13^C glucose). The isotopic tracer was set to ^13^C with a purity of 99%, and the option to correct for natural abundance of the tracer element was disabled, as required for uniformly labeled tracers. Organic acids were processed using low-resolution mode, while amino acids and CoA esters were processed using constant resolution mode (resolution = 40,000), reflecting the high-resolution accurate mass measurements performed via HRES LC-MS/MS. Detailed settings used for tracer purity, resolution setting, charge state, and formula assumptions are given in Table SI 7. For each metabolite, corrected isotopologue intensities were summed across all detected isotopologues from M0 to Mn. The ^13^C-labeled fraction was calculated as the sum of all corrected labeled isotopologues, defined as M+1 to Mn, divided by the total corrected isotopologue signal, defined as M0 to Mn:

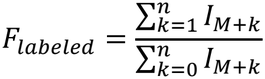

where I_M+k_ is the corrected intensity of the isotopologue with a mass shift of +k (isotopologue number), and n is the highest detected isotopologue for the respective metabolite. The labeled fraction was multiplied by 100 and reported as a percentage of 13C-labeled metabolite:

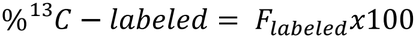

A two-sided Welch’s t-tests with three technical replicates per strain/condition was performed for predefined intermediates of the CETCH pathway and metabolites immediately affected by the genetic intervention for the presentation of metabolite abundances used in Figure 3. For each metabolite, strain CETCH^1.1/2.1^ +B12 and strain CETCH^1.1/2.1^ +B12 +DAP were compared separately against the strain CETCH^-/-^+B12 +DAP data. Since our analysis is hypothesis-driven rather than an untargeted screen across all detected metabolites, we report nominal p-values as p-values, without performing a Benjamini–Hochberg correction.

The statistical analysis presented in the SI Fig. 3d was treated analogously. The percentage of labeling in the five predefined metabolites detected in each strain CETCH^1.1/2.1^ +B_12_ and strain CETCH^1.1/2.1^ +B_12_ +DAP was compared separately against the strain CETCH^-/-^ +B_12_ +DAP using two-sided Welch’s t-tests based on three technical replicates per strain. The natural-abundance-corrected percentage labeling values were used as input for statistical testing. Reported p-values are nominal p-values and were not adjusted for multiple comparisons.

## References

1 Erb, T. J., Jones, P. R. & Bar-Even, A. Synthetic metabolism: metabolic engineering meets enzyme design. Curr Opin Chem Biol 37, 56–62 (2017). 10.1016/j.cbpa.2016.12.023

2 Bar-Even, A., Noor, E., Lewis, N. E. & Milo, R. Design and analysis of synthetic carbon fixation pathways. Proc Natl Acad Sci U S A 107, 8889–8894 (2010). 10.1073/pnas.0907176107

3 Schwander, T., Schada von Borzyskowski, L., Burgener, S., Cortina, N. S. & Erb, T. J. A synthetic pathway for the fixation of carbon dioxide *in vitro*. Science 354, 900–904 (2016). 10.1126/science.aah5237

4 Flamholz, A. I. et al. Revisiting Trade-offs between Rubisco Kinetic Parameters. Biochemistry 58, 3365–3376 (2019). 10.1021/acs.biochem.9b00237

5 Erb, T. J. & Zarzycki, J. A short history of RubisCO: the rise and fall (?) of Nature’s predominant CO_2_ fixing enzyme. Curr Opin Biotechnol 49, 100–107 (2018). 10.1016/j.copbio.2017.07.017

6 Erb, T. J., Brecht, V., Fuchs, G., Müller, M. & Alber, B. E. Carboxylation mechanism and stereochemistry of crotonyl-CoA carboxylase/reductase, a carboxylating enoyl-thioester reductase. Proc Natl Acad Sci U S A 106, 8871–8876 (2009). 10.1073/pnas.0903939106

7 McLean, R. et al. Exploring alternative pathways for the *in vitro* establishment of the HOPAC cycle for synthetic CO_2_ fixation. Sci Adv 9, eadh4299 (2023). 10.1126/sciadv.adh4299

8 Luo, S. et al. Construction and modular implementation of the THETA cycle for synthetic CO_2_ fixation. Nature Catalysis 6, 1228–1240 (2023). 10.1038/s41929-023-01079-z

9 Luo, S. S. et al. A cell-free self-replenishing CO_2_-fixing system. Nature Catalysis 5, 154–162 (2022). 10.1038/s41929-022-00746-x

10 Pandi, A. et al. A versatile active learning workflow for optimization of genetic and metabolic networks. Nat Commun 13, 3876 (2022). 10.1038/s41467-022-31245-z

11 Gleizer, S. et al. Conversion of *Escherichia coli* to Generate All Biomass Carbon from CO_2_. Cell 179, 1255–1263 e1212 (2019). 10.1016/j.cell.2019.11.009

12 Claassens, N. J. et al. Replacing the Calvin cycle with the reductive glycine pathway in *Cupriavidus necator*. Metab Eng 62, 30–41 (2020). 10.1016/j.ymben.2020.08.004

13 Gassler, T. et al. The industrial yeast *Pichia pastoris* is converted from a heterotroph into an autotroph capable of growth on CO_2_. Nat Biotechnol 38, 210–216 (2020). 10.1038/s41587-019-0363-0

14 Schada von Borzyskowski, L., et al. An engineered Calvin-Benson-Bassham cycle for carbon dioxide fixation in *Methylobacterium extorquens* AM1. Metab Eng 47, 423–433 (2018). 10.1016/j.ymben.2018.04.003

15 Mattozzi, M., Ziesack, M., Voges, M. J., Silver, P. A. & Way, J. C. Expression of the sub-pathways of the *Chloroflexus aurantiacus* 3-hydroxypropionate carbon fixation bicycle in *E. coli*: Toward horizontal transfer of autotrophic growth. Metab Eng 16, 130–139 (2013). 10.1016/j.ymben.2013.01.005

16 Schulz-Mirbach, H. et al. New-to-nature CO_2_-dependent acetyl-CoA assimilation enabled by an engineered B_12_-dependent acyl-CoA mutase. Nat Commun 15, 10235 (2024). 10.1038/s41467-024-53762-9

17 Silva-Rocha, R. et al. The Standard European Vector Architecture (SEVA): a coherent platform for the analysis and deployment of complex prokaryotic phenotypes. Nucleic Acids Res 41, D666–675 (2013). 10.1093/nar/gks1119

18 Martínez-García, E., Aparicio, T., de Lorenzo, V. & Nikel, P. I. New transposon tools tailored for metabolic engineering of gram-negative microbial cell factories. Front Bioeng Biotechnol 2, 46 (2014). 10.3389/fbioe.2014.00046

19 Martínez-García, E. et al. SEVA 4.0: an update of the Standard European Vector Architecture database for advanced analysis and programming of bacterial phenotypes. Nucleic Acids Res 51, D1558–D1567 (2023). 10.1093/nar/gkac1059

20 Weber, E., Engler, C., Gruetzner, R., Werner, S. & Marillonnet, S. A modular cloning system for standardized assembly of multigene constructs. PLoS One 6, e16765 (2011). 10.1371/journal.pone.0016765

21 Datsenko, K. A. & Wanner, B. L. One-step inactivation of chromosomal genes in Escherichia coli K-12 using PCR products. Proc Natl Acad Sci U S A 97, 6640–6645 (2000). 10.1073/pnas.120163297

22 Pontrelli, S., et al. *Escherichia coli* as a host for metabolic engineering. Metab Eng 50, 16–46 (2018). 10.1016/j.ymben.2018.04.008

23 Grenier, F., Matteau, D., Baby, V. & Rodrigue, S. Complete Genome Sequence of *Escherichia coli* BW25113. Genome Announc 2 (2014). 10.1128/genomeA.01038-14

24 Baba, T. et al. Construction of *Escherichia coli* K-12 in-frame, single-gene knockout mutants: the Keio collection. Mol Syst Biol 2, 2006 0008 (2006). 10.1038/msb4100050

25 Rainaldi, V. et al. Modular *in vivo* engineering of the reductive methylaspartate cycles for synthetic CO_2_ fixation. bioRxiv, 2025.2011.2012.688011 (2025). 10.1101/2025.11.12.688011

26 Sanchez, S., Rodríguez-Sanoja, R., Ramos, A. & Demain, A. L. Our microbes not only produce antibiotics, they also overproduce amino acids. J Antibiot (Tokyo) (2017). 10.1038/ja.2017.142

27 Barreteau, H. et al. Cytoplasmic steps of peptidoglycan biosynthesis. FEMS Microbiol Rev 32, 168–207 (2008). 10.1111/j.1574-6976.2008.00104.x

28 Berger, E. A. & Heppel, L. A. A binding protein involved in the transport of cystine and diaminopimelic acid in *Escherichia coli*. J Biol Chem 247, 7684–7694 (1972).

29 Vick, J. E., et al. *Escherichia coli* enoyl-acyl carrier protein reductase (FabI) supports efficient operation of a functional reversal of beta-oxidation cycle. Appl Environ Microbiol 81, 1406–1416 (2015). 10.1128/AEM.03521-14

30 Vandova, G. A. et al. Heterologous expression of diverse propionyl-CoA carboxylases affects polyketide production in *Escherichia coli*. J Antibiot 70, 859–863 (2017). 10.1038/ja.2017.38

31 Rodriguez, E. & Gramajo, H. Genetic and biochemical characterization of the alpha and beta components of a propionyl-CoA carboxylase complex of *Streptomyces coelicolor* A3(2). Microbiology (Reading) 145 ( Pt 11), 3109–3119 (1999). 10.1099/00221287-145-11-3109

32 Froese, D. S. et al. Sleeping beauty mutase (sbm) is expressed and interacts with *ygfD* in *Escherichia coli*. Microbiol Res 164, 1–8 (2009). 10.1016/j.micres.2008.08.006

33 Bullock, H. A., Reisch, C. R., Burns, A. S., Moran, M. A. & Whitman, W. B. Regulatory and functional diversity of methylmercaptopropionate coenzyme A ligases from the dimethylsulfoniopropionate demethylation pathway in *Ruegeria pomeroyi* DSS-3 and other proteobacteria. J Bacteriol 196, 1275–1285 (2014). 10.1128/JB.00026-14

34 Farewell, A., Diez, A. A., DiRusso, C. C. & Nystrom, T. Role of the *Escherichia coli* FadR regulator in stasis survival and growth phase-dependent expression of the *uspA*, *fad*, and *fab* genes. J Bacteriol 178, 6443–6450 (1996). 10.1128/jb.178.22.6443-6450.1996

35 Clark, D. P. & Cronan, J. E. Two-Carbon Compounds and Fatty Acids as Carbon Sources. EcoSal Plus 1 (2005). 10.1128/ecosalplus.3.4.4

36 Zhang, H., Boghigian, B. A. & Pfeifer, B. A. Investigating the role of native propionyl-CoA and methylmalonyl-CoA metabolism on heterologous polyketide production in *Escherichia coli*. Biotechnol Bioeng 105, 567–573 (2010). 10.1002/bit.22560

37 Cronan, J. E., Jr. & Waldrop, G. L. Multi-subunit acetyl-CoA carboxylases. Prog Lipid Res 41, 407–435 (2002). 10.1016/s0163-7827(02)00007-3

38 Scheffen, M. et al. A new-to-nature carboxylation module to improve natural and synthetic CO_2_ fixation. Nature Catalysis 4, 105–115 (2021). 10.1038/s41929-020-00557-y

39 Polakis, S. E., Guchhait, R. B., Zwergel, E. E., Lane, M. D. & Cooper, T. G. Acetyl coenzyme A carboxylase system of *Escherichia coli*. Studies on the mechanisms of the biotin carboxylase-and carboxyltransferase-catalyzed reactions. J Biol Chem 249, 6657–6667 (1974).

40 Soriano, A., et al. *Escherichia coli* acetyl-coenzyme A carboxylase: characterization and development of a high-throughput assay. Anal Biochem 349, 268–276 (2006). 10.1016/j.ab.2005.10.044

41 Park, J. O. et al. Metabolite concentrations, fluxes and free energies imply efficient enzyme usage. Nat Chem Biol 12, 482–489 (2016). 10.1038/nchembio.2077

42 Gonzalez-Garcia, R. A. et al. Awakening sleeping beauty: production of propionic acid in *Escherichia coli* through the *sbm* operon requires the activity of a methylmalonyl-CoA epimerase. Microb Cell Fact 16, 121 (2017). 10.1186/s12934-017-0735-4

43 Meyer, E., Leonard, N. J., Bhat, B., Stubbe, J. & Smith, J. M. Purification and characterization of the *purE*, *purK*, and *purC* gene products: identification of a previously unrecognized energy requirement in the purine biosynthetic pathway. Biochemistry 31, 5022–5032 (1992). 10.1021/bi00136a016

44 Mueller, E. J., Meyer, E., Rudolph, J., Davisson, V. J. & Stubbe, J. N5-carboxyaminoimidazole ribonucleotide: evidence for a new intermediate and two new enzymatic activities in the de novo purine biosynthetic pathway of *Escherichia coli*. Biochemistry 33, 2269–2278 (1994). 10.1021/bi00174a038

45 Mainguet, S. E., Gronenberg, L. S., Wong, S. S. & Liao, J. C. A reverse glyoxylate shunt to build a non-native route from C4 to C2 in *Escherichia coli*. Metab Eng 19, 116–127 (2013). 10.1016/j.ymben.2013.06.004

46 Kim, J. & Copley, S. D. Inhibitory cross-talk upon introduction of a new metabolic pathway into an existing metabolic network. Proc Natl Acad Sci U S A 109, E2856–2864 (2012). 10.1073/pnas.1208509109

47 Schulz-Mirbach, H., Dronsella, B. & Erb, T. J. *Escherichia coli* selection strains for growth-coupled metabolic engineering. Trends Biotechnol 44, 92–110 (2025). 10.1016/j.tibtech.2025.06.015

48 Turlin, J. et al. Synthetic C_1_ metabolism in *Pseudomonas putida* enables strict formatotrophy and methylotrophy via the reductive glycine pathway. mBio 16, e0197625 (2025). 10.1128/mbio.01976-25

49 Schulz-Mirbach, H. et al. Combining evolution and machine learning-guided pathway optimization to engineer a novel methylsuccinate module for synthetic C1 metabolism *in vivo* bioRxiv, 2026.2001.2016.699985 (2026). 10.64898/2026.01.16.699985

50. 50 Green, M. R. & Sambrook, J. Molecular cloning : a laboratory manual. 4th edn, (Cold Spring Harbor Laboratory Press, 2012).

51 Grant, S. G., Jessee, J., Bloom, F. R. & Hanahan, D. Differential plasmid rescue from transgenic mouse DNAs into *Escherichia coli* methylation-restriction mutants. Proc Natl Acad Sci U S A 87, 4645–4649 (1990). 10.1073/pnas.87.12.4645

52 Manoil, C. & Beckwith, J. Tn*phoA*: a transposon probe for protein export signals. Proc Natl Acad Sci U S A 82, 8129–8133 (1985). 10.1073/pnas.82.23.8129

53 Reisch, C. R. & Prather, K. L. The no-SCAR (Scarless Cas9 Assisted Recombineering) system for genome editing in *Escherichia coli*. Sci Rep 5, 15096 (2015). 10.1038/srep15096

54 Vallenet, D. et al. MicroScope in 2017: an expanding and evolving integrated resource for community expertise of microbial genomes. Nucleic Acids Res 45, D517–D528 (2017). 10.1093/nar/gkw1101

55 Moore, L. R. et al. Revisiting the y-ome of *Escherichia coli*. Nucleic Acids Res 52, 12201–12207 (2024). 10.1093/nar/gkae857

56 Millard, P. et al. IsoCor: isotope correction for high-resolution MS labeling experiments. Bioinformatics 35, 4484–4487 (2019). 10.1093/bioinformatics/btz209

