## Supplementary Information for "Implementation of the core sequence of the synthetic CETCH cycle for CO_2_-fixation into *Escherichia coli* rescues cell wall-biosynthesis"

* Corresponding author: toerb@mpi-marburg.mpg.de

### Supplementary Figures

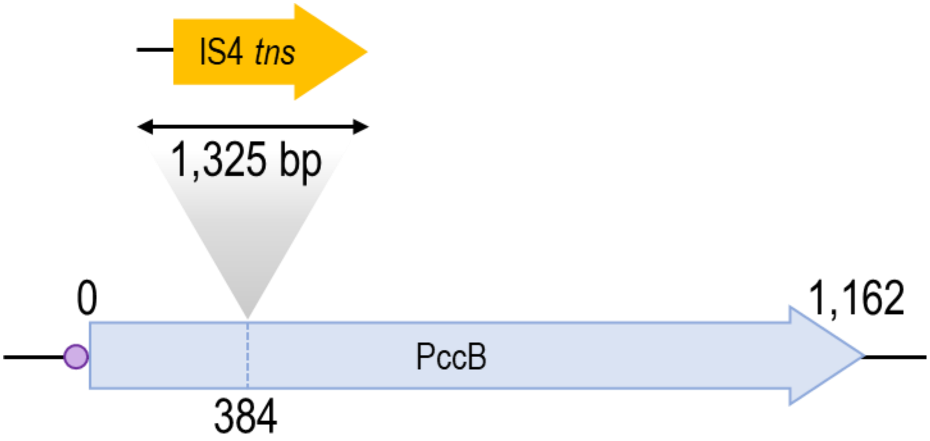


**Supplementary Figure 1:** *pccB* gene being disrupted by the *E. coli*’s IS4 transposable element. The numbers represent the topology of the elements shown here, taking the first nucleotide of the coding region of the *pccB* gene as the starting point. The purple sphere indicates the ribosome binding site (RBS).

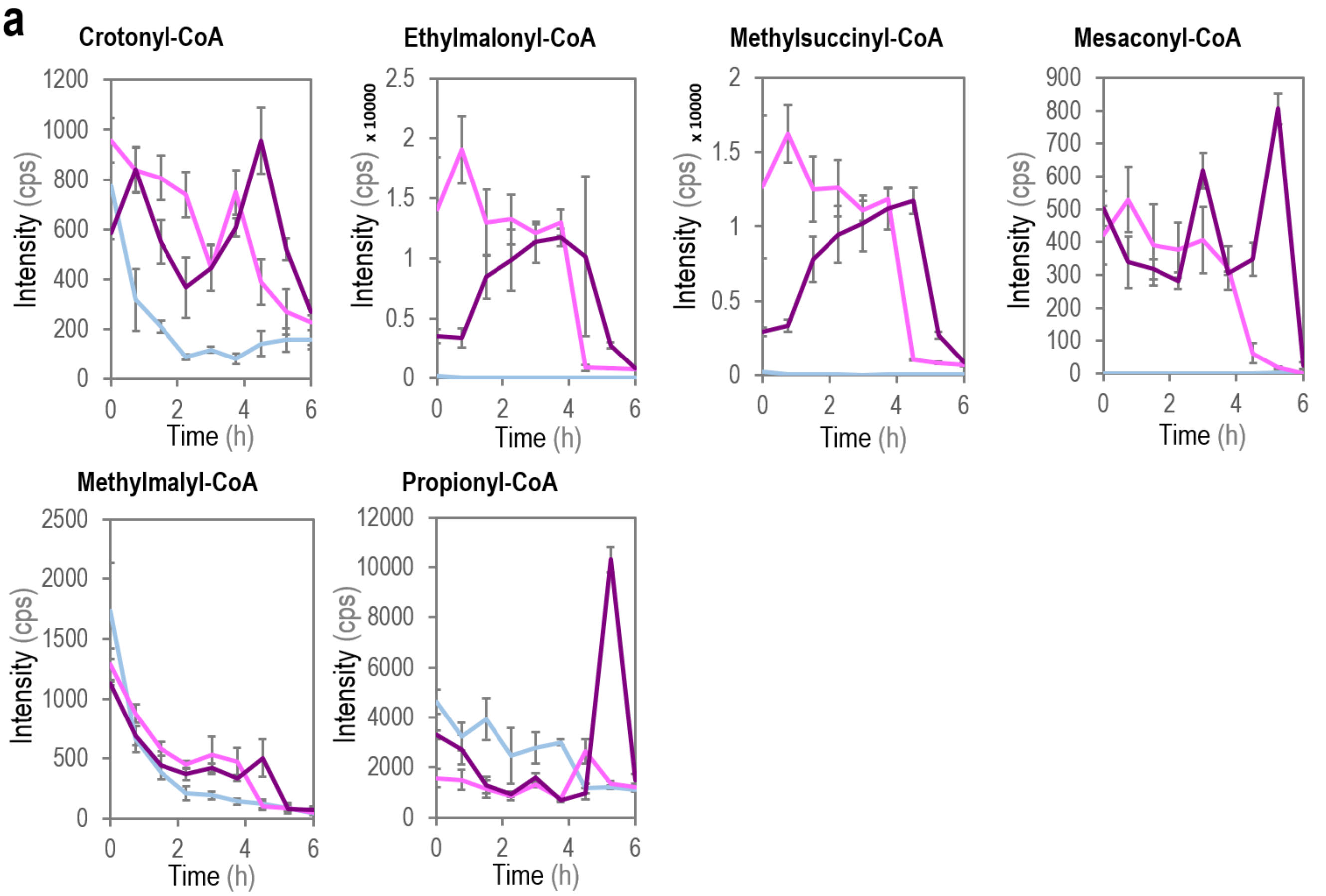


**Supplementary Figure 2a:** Relative abundance of intracellular CoA derivatives in the SCAaux strain operating the in vivo sCETCH system (not included in main figures). The methodology employed is described in the 'Endometabolomic analysis' section of **Materials and Methods**. Each bar represents the mean value ± standard deviation of triplicate technical replicates processed in parallel from a single bioreactor culture. **Cps**, counts per second.

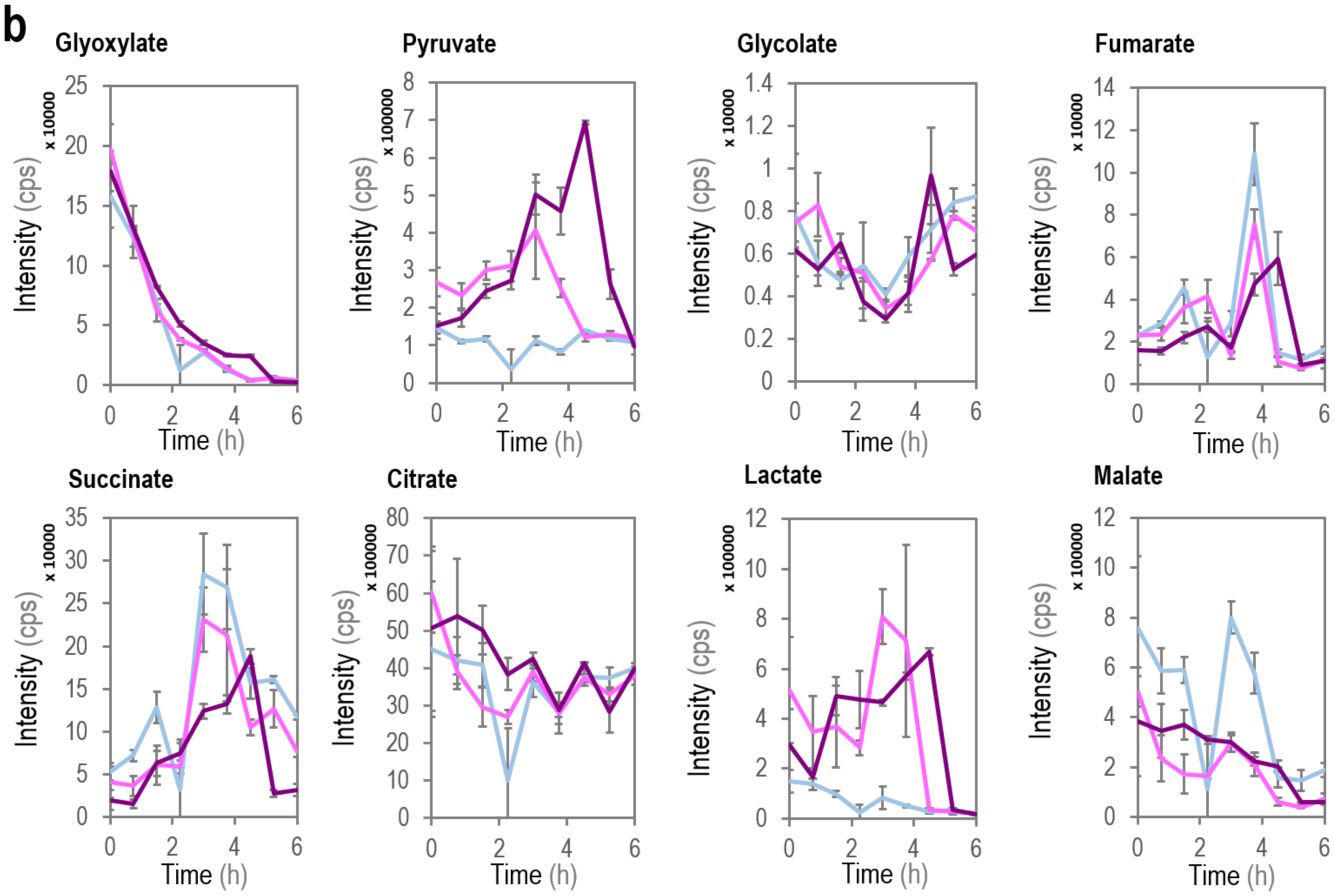


**Supplementary Figure 2b:** Relative abundance of intracellular organic acids in the SCAaux strain operating the *in vivo* sCETCH system (not included in main figures). The methodology employed is described in the 'Endometabolomic analysis' section of **Materials and Methods**. Each bar represents the mean value ± standard deviation of triplicate technical replicates processed in parallel from a single bioreactor culture. **Cps**, counts per second.

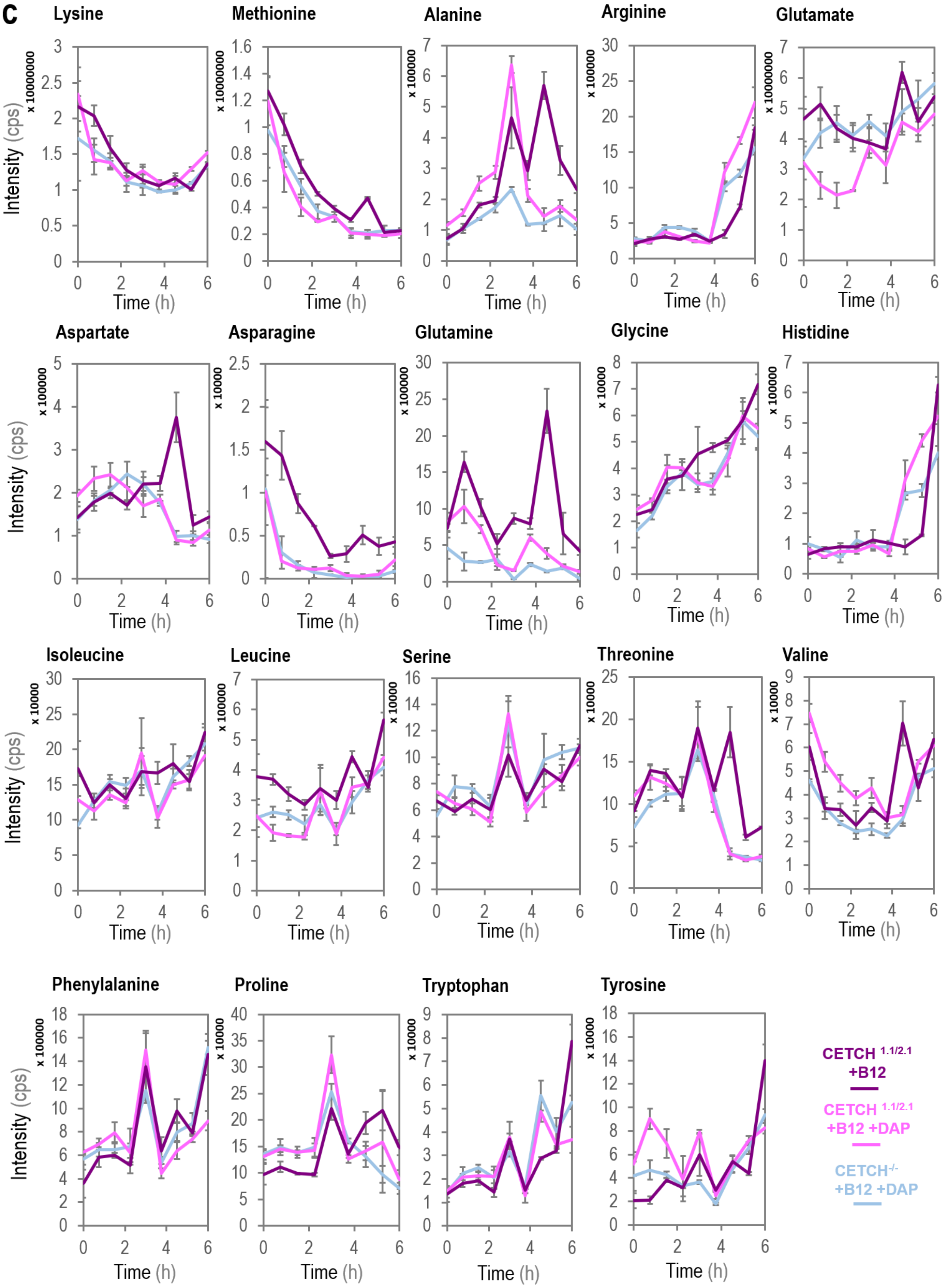


**Supplementary Figure 2c:** Relative abundance of intracellular amino acids in the SCAaux strain operating the *in vivo* sCETCH system (not included in main figures). The methodology employed is described in the 'Endometabolomic analysis' section of **Materials and Methods**. Each bar represents the mean value ± standard deviation of triplicate technical replicates processed in parallel from a single bioreactor culture. **Cps**, counts per second.

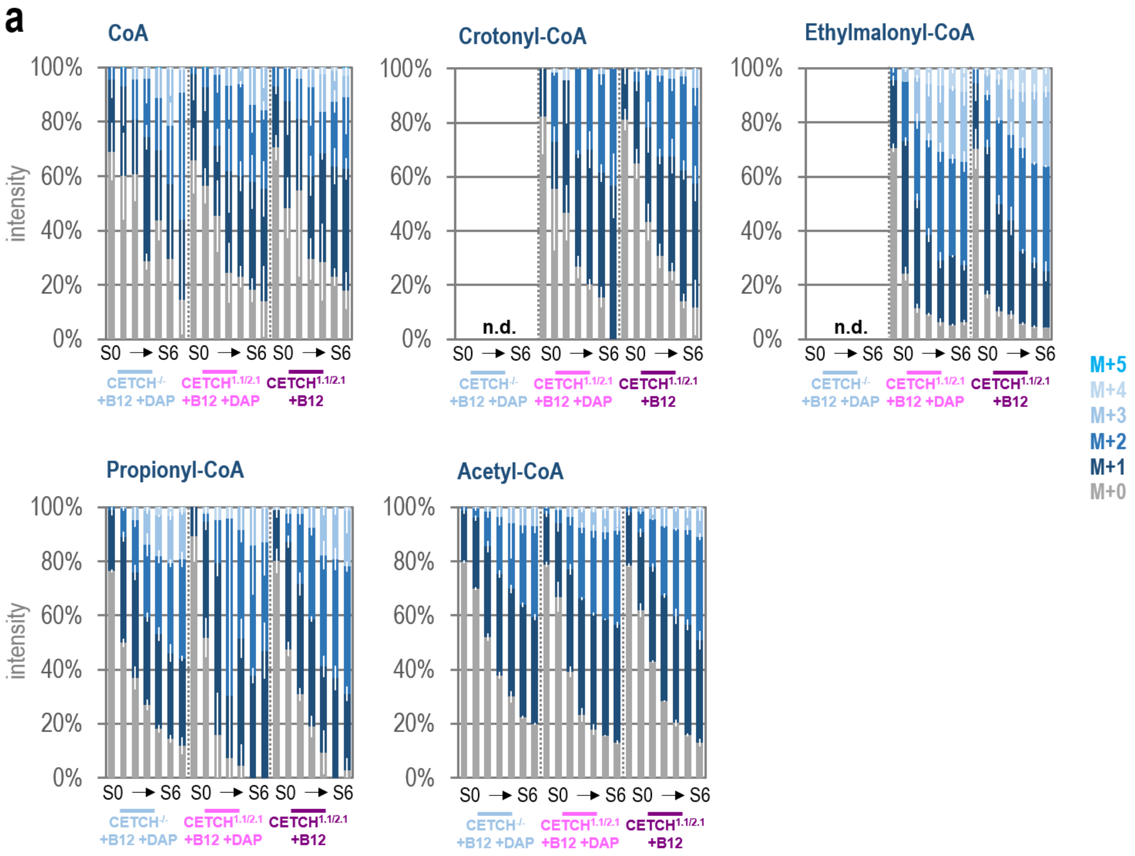


**Supplementary Figure 3a:** Relative isotopic enrichment of intracellular CoA derivatives in the presence of $^{13}CO_2$ in the SCAaux strain operating the *in vivo* sCETCH system (not included in main figures). The methodology employed is described in the 'Endometabolomic analysis' section of **Materials and Methods**. When applicable, each bar represents the mean value ± standard deviation of triplicate measurements processed in parallel from the cell cultures. n.d., not detected in control strain.

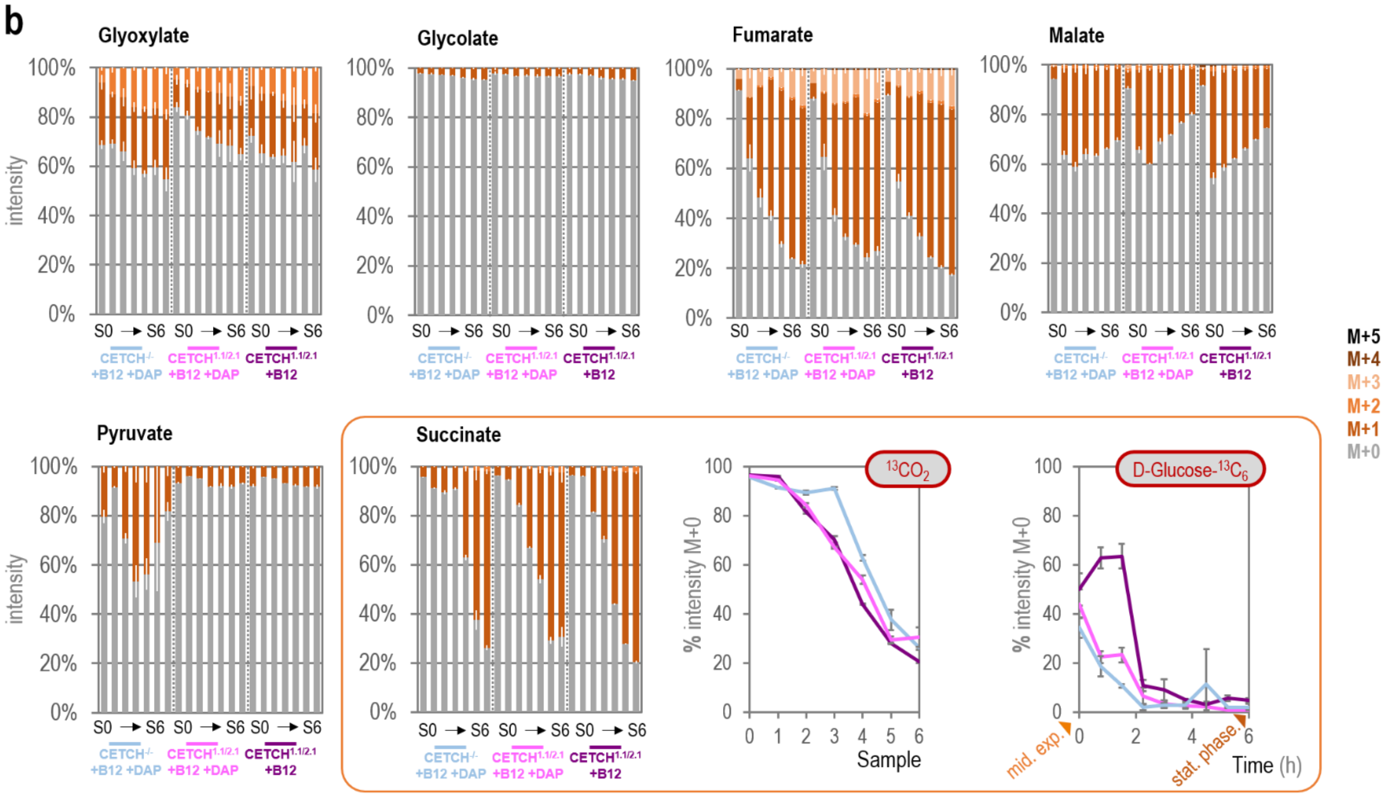



**Supplementary Figure 3b:** Relative isotopic enrichment of intracellular organic acids in the presence of $^{13}CO_2$ (and the comparison involving D-Glucose-$^{13}C_6$ in the context of succinate) in the SCAaux strain operating the *in vivo* sCETCH system (not included in main figures). The methodology employed is described in the 'Endometabolomic analysis' section of **Materials and Methods**. When applicable, each bar represents the mean value ± standard deviation of triplicate measurements processed in parallel from the cell cultures.

**c**

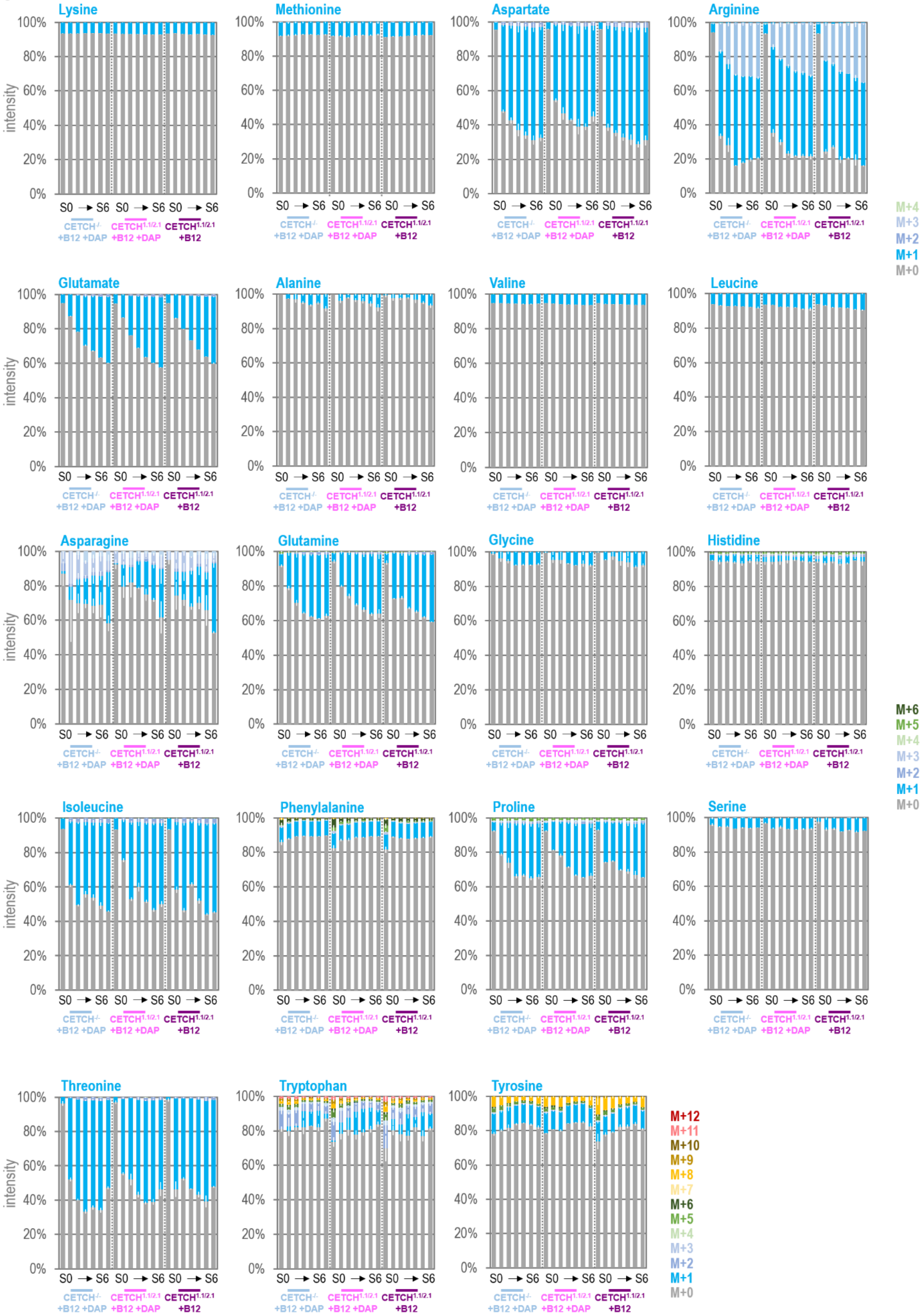



**Supplementary Figure 3c:** Relative isotopic enrichment of intracellular amino acids in the presence of $^{13}CO_2$ in the SCAaux strain operating the in vivo sCETCH system (not included in main figures). The methodology employed is described in the 'Endometabolomic analysis' section of **Materials and Methods**. When applicable, each bar represents the mean value ± standard deviation of triplicate measurements processed in parallel from the cell cultures.

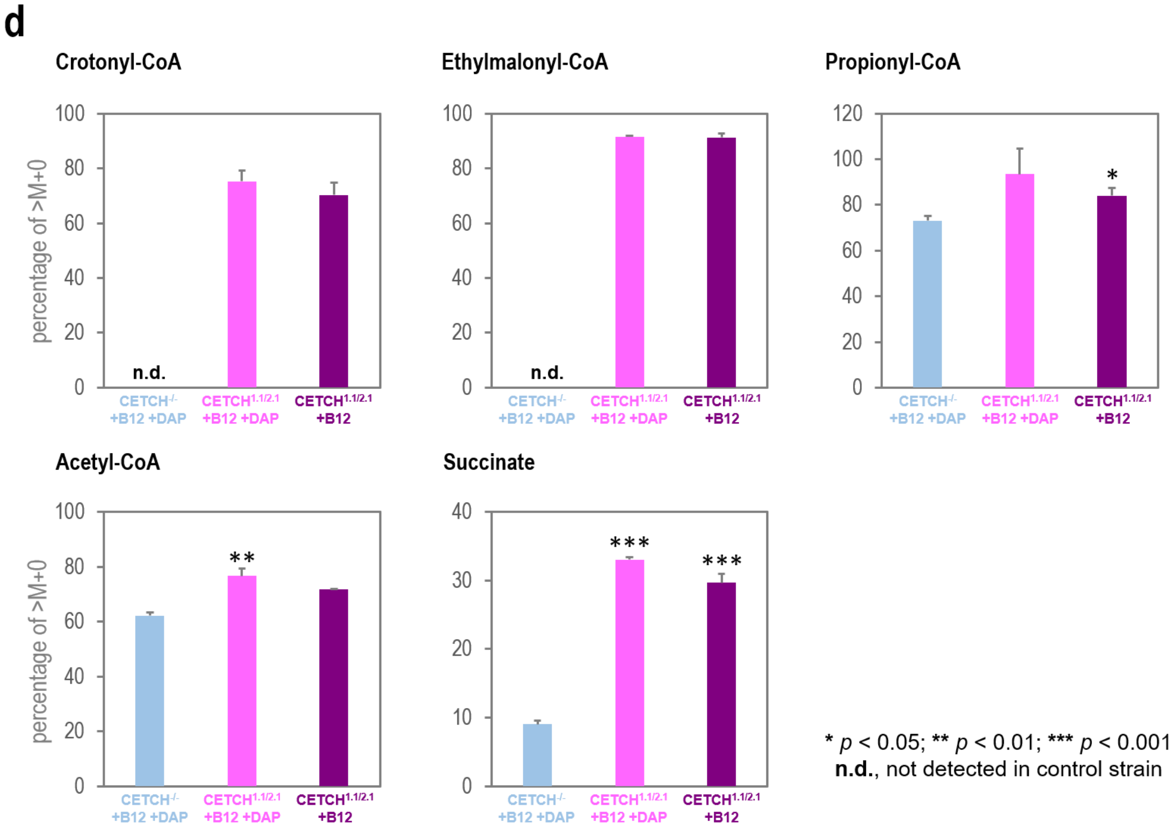


**Supplementary Figure 3d:** Relative isotopic enrichment, expressed as percentage of >M+0, was determined *via* HRES LC-MS/MS for intracellular reference metabolites in SCAaux strains operating the *in vivo* sCETCH system in the presence of $^{13}CO_2$. Metabolite identity was determined based on mass-to-charge ratio and retention time compared to chemically pure standards. Natural isotope abundance correction was performed as described in **Materials and Methods**. Each bar represents the mean value ± standard deviation of triplicate technical replicates processed in parallel from a single bioreactor culture. Statistical significance was assessed at sample point 3 (mid-exponential phase) by two-sided Welch's t-test comparing each $CETCH^{1.1/2.1}$ strain condition against the $CETCH^{-/-}$ control; * $p < 0.05$; ** $p < 0.01$; *** $p < 0.001$. n.d., not detected in control strain.

**e**

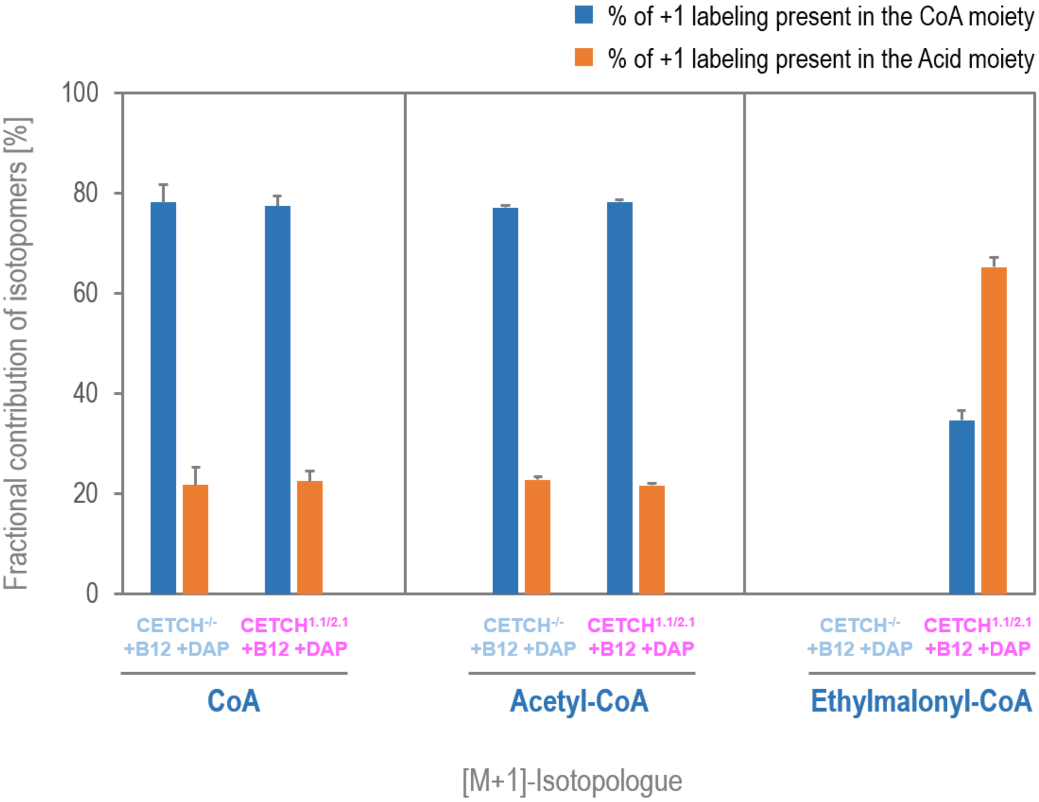


**Supplementary Figure 3e:** Fractional contribution of M+1 positional isotopomers determined by fragmentation analysis (MRM) following $^{13}CO_2$ labeling. For each CoA ester, the M+1 isotopologue was fragmented to determine whether the incorporated $^{13}C$ label was located in the CoA moiety or in the organic acyl moiety. Labelling assigned to the fragment ion (*e.g.*, 811→429, M1.1) was interpreted as $^{13}C$ incorporation into the CoA moiety, whereas labelling assigned to the neutral loss (*e.g.*, 811→428, M1.0) was interpreted as $^{13}C$ incorporation into the organic moiety. Bars represent the relative contribution of the M+1 isotopomer labelled in the CoA moiety and the M+1 isotopomer labelled in the organic moiety for each metabolite in the $CETCH^{-/-}$ and the $CETCH^{1.1/2.1}$ strains at sample point 5 (selected to maximize metabolite concentrations). Both strains were supplemented with $B_{12}$ and DAP to ensure equivalent growth conditions. Each bar represents the mean value ± standard deviation of triplicate technical replicates processed in parallel from a single bioreactor culture.

**a**

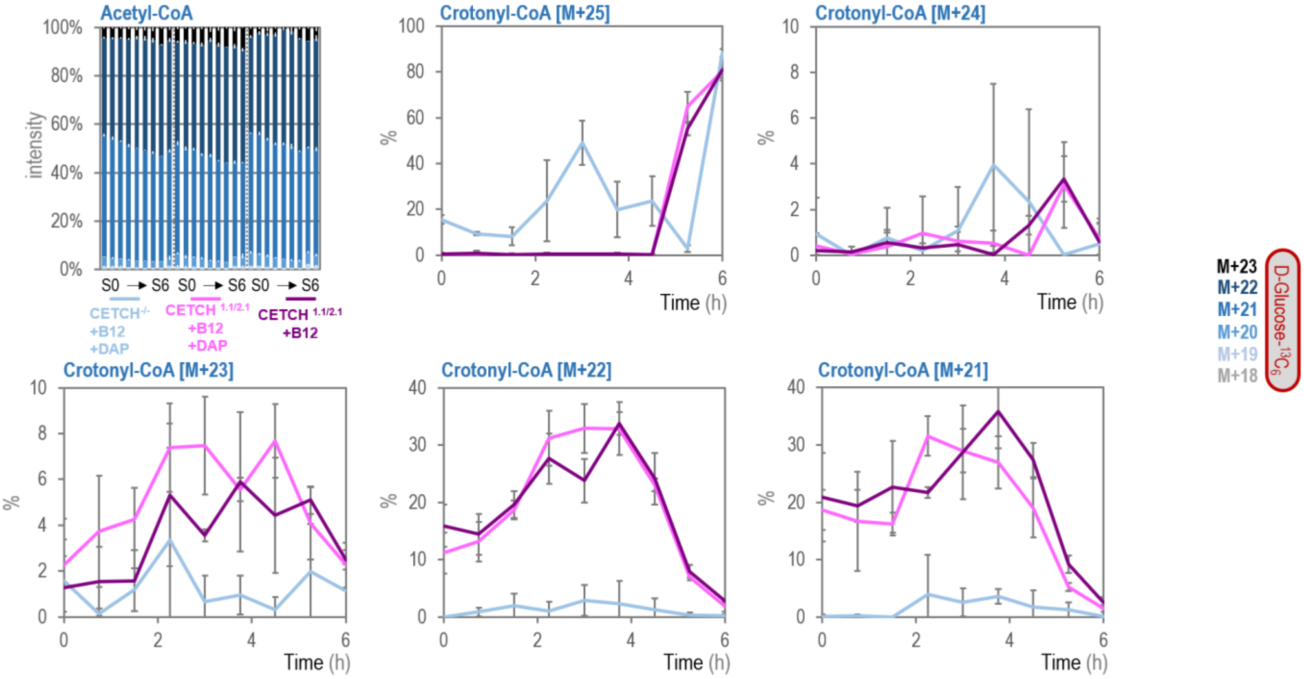



**Supplementary Figure 4a:** Relative isotopic enrichment of intracellular CoA derivatives in the presence of D-Glucose-$^{13}C_6$ in the SCAaux strain operating the *in vivo* sCETCH system (not included in main figures). The methodology employed is described in the 'Endometabolomic analysis' section of **Materials and Methods**. When applicable, each bar represents the mean value ± standard deviation of triplicate measurements processed in parallel from the cell cultures.

**b**

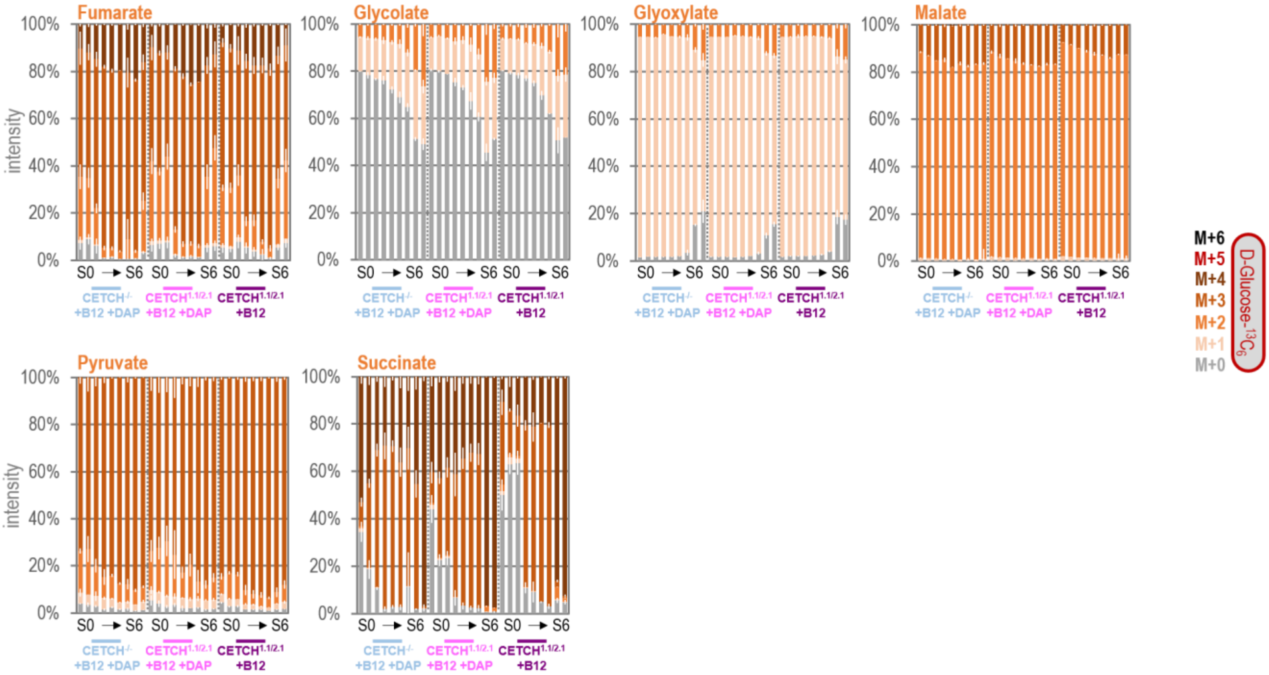



**Supplementary Figure 4b:** Relative isotopic enrichment of intracellular organic acids in the presence of D-Glucose-$^{13}C_6$ in the SCAaux strain operating the *in vivo* sCETCH system (not included in main figures). The methodology employed is described in the 'Endometabolomic analysis' section of **Materials and Methods**. When applicable, each bar represents the mean value ± standard deviation of triplicate measurements processed in parallel from the cell cultures.

**c**

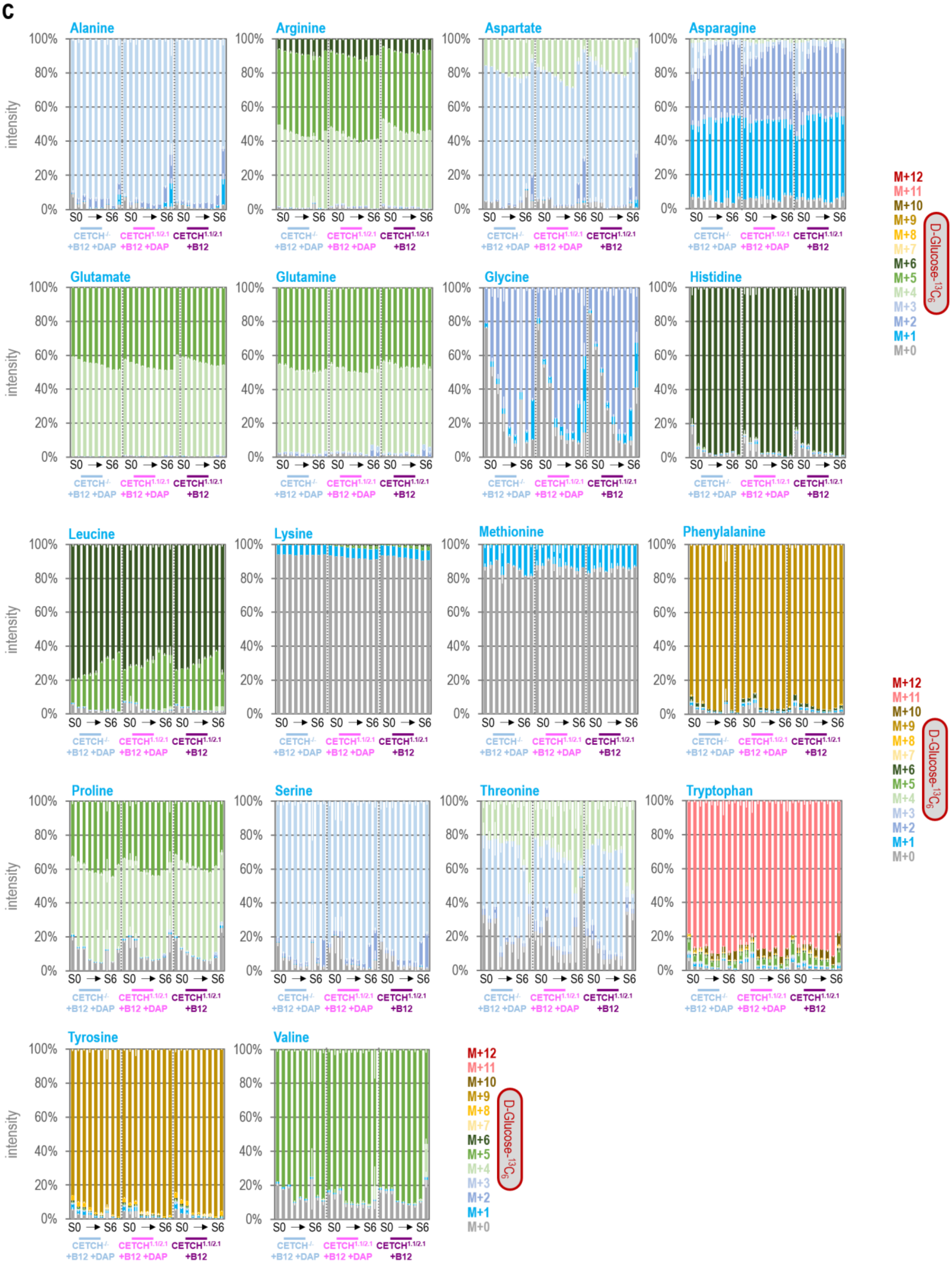


**Supplementary Figure 4c:** Relative isotopic enrichment of intracellular amino acids in the presence of D-Glucose-$^{13}C_6$ in the SCAaux strain operating the *in vivo* sCETCH system (not included in main figures). The methodology employed is described in the 'Endometabolomic analysis' section of **Materials and Methods**. When applicable, each bar represents the mean value ± standard deviation of triplicate measurements processed in parallel from the cell cultures.

### Supplementary Tables

**Table SI 1:** Expression validation and quantitative abundance of CETCH pathway enzymes in *E. coli*

| Abb. | Enzyme Name | Origin | Heterologous expression | Codon opt. | Expression validation | Quantitative value |
|---|---|---|---|---|---|---|
| PA4198 | Crotonyl-CoA ligase | *Pseudomonas aeruginosa* PAO1 | Y | N | Proteomics | $6.18 \pm 2.33 \cdot 10^8$ intensity (iBAQ) |
| Ccr | Crotonyl-CoA carboxylase/reductase | *Methylobacterium extorquens* AM1 | Y | N | Enzyme assay in cell extracts | 42.23 nmol $min^{-1}$ $mg^{-1}$ protein |
| Epi | Ethylmalonyl-/Methylmalonyl-CoA epimerase | | Y | Y | Proteomics | $9.93 \pm 1.93 \cdot 10^8$ intensity (iBAQ) |
| Ecm | Ethylmalonyl-CoA mutase | | Y | Y | Proteomics | $1.88 \pm 0.90 \cdot 10^8$ intensity (iBAQ) |
| Mco | Methylsuccinyl-CoA oxidase | | Y | Y | Proteomics | $5.54 \pm 2.03 \cdot 10^8$ intensity (iBAQ) |
| Mch | Mesaconyl-CoA hydratase | | Y | Y | Proteomics | $6.37 \pm 1.94 \cdot 10^8$ intensity (iBAQ) |
| Mcl1 | β-Methylmalyl-CoA lyase | | Y | Y | Proteomics | $8.40 \pm 0.76 \cdot 10^8$ intensity (iBAQ) |
| ScpA | “Sleeping beauty” Methylmalonyl-CoA mutase | *Escherichia coli* | N | N | Antibody detection [32] | qualitative readout |
| Acc | Acetyl-CoA carboxylase (used as Propionyl-CoA carboxylase) | *Escherichia coli* | N | N | Sensor metabolite 6-dEB readout [30] | $0.5 \pm 0.3$ mg $l^{-1}$ |

Protein abundance values were determined by mass spectrometry-based proteomics in two independent biological samples of *E. coli* K-12 MG1655 expressing the indicated genes, harvested at mid-exponential phase, and are expressed as iBAQ (intensity-Based Absolute Quantification) intensity, shown as mean ± standard deviation (n = 2). Crotonyl-CoA carboxylase/reductase (Ccr) enzymatic activity was determined *in vitro* using cell-free extracts derived from *E. coli* K-12 MG1655, harboring plasmids pS224·sCETCH2 and pS438·sMch·sMcl1·PA4198, harvested at mid-exponential phase. The coupled assay consisted of the activation of crotonate to crotonyl-CoA by PA4198, followed by carboxylation/reduction of crotonyl-CoA to ethylmalonyl-CoA by Ccr. The reaction was carried out in 100 mM HEPES buffer (pH 7.5) supplemented with 5 mM $MgCl_2$, 50 µM NADPH, 100 mM $NaHCO_3$, 2 mM ATP, and 0.4 mM CoA, using 0.8 mM crotonate as substrate. Activity is expressed as $nmol \cdot min^{-1} \cdot mg^{-1}$ protein. ScpA and Acc (used here as propionyl-CoA carboxylase) values were obtained from previously published work [1,2].


[32] Froese, D. S. *et al.* Sleeping beauty mutase (sbm) is expressed and interacts with *ygfD* in *Escherichia coli*. *Microbiol Res* **164**, 1-8 (2009).

[30] Vandova, G. A. *et al.* Heterologous expression of diverse propionyl-CoA carboxylases affects polyketide production in *Escherichia coli*. *J Antibiot* **70**, 859-863 (2017).

**Table SI 2:** Oligonucleotides used in this study

| **Name** | **Sequence** (5' → 3')[a,b] | **Tm** (ºC) | **Use** |
|---|---|---|---|
| suc_guide1 | *ATCCAACAGCGTATCGAGTC*<u>GTTTTAGAGCTAGAAATAGCAAG</u> | 74 | Generation of sgRNA targeting the *sucA* (BW25113_0726) protospacer |
| suc_guide2 | *GTTGCGCTTGATCCGCTGAC*<u>GTTTTAGAGCTAGAAATAGCAAG</u> | 77 | Generation of sgRNA targeting the *sucC* (BW25113_0728) protospacer |
| scp_guide | *CCAGCAGATTGCCGATAACG*<u>GTTTTAGAGCTAGAAATAGCAAG</u> | 75 | Generation of sgRNA targeting the s*cpC* (BW25113_2920) protospacer |
| sucUp_fw | TAT**AAGCTT**CAGGCTTGTTAGCGGCATATC (*Hin*dIII) | 70 | Oligonucleotides used to generate the ~1 kb recombineering fragment for Δ*sucABCD* |
| sucUp_rv | TTACAGATAT**GCGGCCGC**ATACGTGATCCCTTAAGCATC (*Not*I) | 77 | |
| sucDown_fw | TAT**GCGGCCGC**ATATCTGTAATAAGAAATAGCCCTCG (*Not*I) | 74 | |
| sucDown_rv | TAT**GGATCC**GATTTTCTTCAGCAACAGC (*Bam*HI) | 69 | |
| scpUp_fw | TAT**AAGCTT**GACTGTTTTATCTCGTTGCAAATTG (*Hin*dIII) | 67 | Oligonucleotides used to generate the ~1 kb recombineering fragment for Δ*scpBC* |
| scpUp_rv | AGTCATTAA**GCGGCCGC**ATAAAAATTCCTTTAATCAAAATATTGCG (*Not*I) | 73 | |
| scpDown_fw | TAT**GCGGCCGC**TTAATGACTCGTCCCGTCACG (*Not*I) | 80 | |
| scpDown_rv | TAT**GGATCC**GTTGAGTTCAGCGAAAATGGCG (*Bam*HI) | 74 | |

[a]The target region within the sequence is shown in italics; the underlined portion represents the tracer RNA.

[b]Bold letters indicate recognition site for the restriction enzymes.

**Table SI 3:** Chromatographic Parameters

| Method | Analytes | Column | Buffer | Gradient Profile | | Flow rate | Temp. | Inj. Volume |
|---|---|---|---|---|---|---|---|---|
| **Free Acids** | Glyoxylate<br>Glycolate<br>Pyruvate<br>Lactate<br>Fumerate<br>Malate<br>Succinate<br>Alpha-Ketogluterate<br>Citrate | Kinetex EVO C18 (150 × 2.1 mm, 3 µm particle size, 100 Å pore size, Phenomenex)<br>+<br>Kinetex EVO C18 guard column (20 × 2.1 mm, 3 µm particle size, Phenomoenex) | 0.1 % Formic Acid in Water (A)<br><br>0.1 % Formic Acid in MeOH (B) | Time<br>0<br>5<br>6<br>8<br>8.1<br>12 | %B<br>0<br>0<br>100<br>100<br>0<br>0 | 0.2 ml/min | 25 °C | 1 µl |
| **Amino Acids** | Tryptophane<br>Diaminopimelinic Acid<br>Diaminopimelinic Ac<br>Tyrosine<br>Arginine<br>Phenylalanine<br>Histidine<br>Methionine<br>Glutamate<br>Glutamine<br>Lysine<br>Aspartate<br>Asparagine<br>Isoleucine<br>Leucine<br>Threonine<br>Valine<br>Prolin<br>Serine<br>Alanine<br>Glycine | ZicHILIC SeQuant (150 × 2.1 mm, 3.5 µm particle size, 100 Å pore size)<br>+<br>ZicHILIC guard column (20 × 2.1 mm, 5 µm particle size) (Merck KgAA) | 0.1 % Formic acid in 99:1 Water:ACN (A)<br><br>0.1 % Formic acid in 99:1 ACN:Water (B) | Time<br>0<br>8<br>10<br>12<br>12.1<br>15 | %B<br>80<br>60<br>10<br>10<br>80<br>80 | 0.3 ml/min | 25 °C | 1 µl |

| | | | | | | | | |
|---|---|---|---|---|---|---|---|---|
| **CoA-Esters** | B-Methylmalyl-CoA<br>Ethylmalonyl-CoA<br>Methylsuccinyl-CoA<br>Mesaconyl-CoA<br>Succinyl-CoA<br>Methylmalonyl-CoA<br>Crotonyl-CoA<br>Propionyl-CoA<br>Acetyl-CoA<br>CoA | Kinetex EVO C18 (150 × 2.1 mm, 3 µm particle size, 100 Å pore size, Phenomenex)<br>+<br>Kinetex EVO C18 guard column (20 × 2.1 mm, 3 µm particle size, Phenomoenex) | 50 mM Ammonium Acetate in Water at a pH of 8.1 (A)<br>100 % methanol (B) | Time<br>0<br>2<br>5<br>8<br>10<br>11<br>12<br>18 | %B<br>0<br>0<br>6<br>23<br>80<br>80<br>0<br>0 | 0.25 ml/min | 25 °C | 1 µl |

**Table SI 4:** Compound specific MS Parameters, targeted Analysis

| Method | Analytes | Precursor Ion [m/] | Precursor Ion [m/] | Dwell time [msec] | Fragmentor Voltage [V] | Collision Energy [eV] | Cell Accelerator Voltage [V] | Polarity |
|---|---|---|---|---|---|---|---|---|
| **Free Acids** | Citrate | 191 | 111.1 | 20 | 380 | 11 | 5 | Negative |
| | Citrate | 191 | 85.1 | 20 | 380 | 14 | 5 | Negative |
| | Alphaketoglutarate | 145.1 | 101.1 | 20 | 380 | 5 | 5 | Negative |
| | Alphaketoglutarate | 145.1 | 57.2 | 20 | 380 | 8 | 5 | Negative |
| | Malate | 133.1 | 115.1 | 20 | 380 | 8 | 5 | Negative |
| | Malate | 133.1 | 71.2 | 20 | 380 | 12 | 5 | Negative |
| | Succinate | 117.2 | 73.2 | 20 | 380 | 9 | 5 | Negative |
| | Succinate | 117.2 | 55.1 | 20 | 380 | 15 | 5 | Negative |
| | Fumarate | 115.1 | 71.2 | 20 | 380 | 4 | 5 | Negative |
| | Fumarate | 115.1 | 27.3 | 20 | 380 | 9 | 5 | Negative |
| | Lactate | 89.2 | 89.2 | 20 | 380 | 0 | 5 | Negative |
| | Lactate | 89.2 | 71.3 | 20 | 380 | 10 | 5 | Negative |
| | Pyruvate | 87.1 | 87.1 | 20 | 380 | 0 | 5 | Negative |
| | Pyruvate | 87.1 | 43.1 | 20 | 380 | 4 | 5 | Negative |
| | Glycolate | 75.2 | 75.2 | 20 | 380 | 0 | 5 | Negative |
| | Glycolate | 75.2 | 47.2 | 20 | 380 | 6 | 5 | Negative |
| | Glyoxylate | 73.2 | 73.2 | 20 | 380 | 0 | 5 | Negative |
| | Glyoxylate | 73.2 | 45.2 | 20 | 380 | 7 | 5 | Negative |
| **Amino Acids** | Aspartate | 134.1 | 88 | 20 | 380 | 9 | 5 | Positive |
| | Aspartate | 134.1 | 74 | 20 | 380 | 14 | 5 | Positive |
| | Asparagine | 133 | 87.1 | 20 | 380 | 17 | 5 | Positive |
| | Asparagine | 133 | 74.2 | 20 | 380 | 16 | 5 | Positive |
| | Isoleucine | 132.1 | 86.1 | 20 | 380 | 8 | 5 | Positive |
| | Leucine | 132.1 | 86.1 | 20 | 380 | 8 | 5 | Positive |
| | Isoleucine | 132.1 | 69.1 | 20 | 380 | 18 | 5 | Positive |
| | Leucine | 132.1 | 30.3 | 20 | 380 | 18 | 5 | Positive |
| | Cystein | 122 | 76.1 | 20 | 380 | 13 | 5 | Positive |
| | Cystein | 122 | 59.2 | 20 | 380 | 24 | 5 | Positive |
| | Threonin | 120.2 | 74.1 | 20 | 380 | 8 | 5 | Positive |
| | Threonin | 120.2 | 55.9 | 20 | 380 | 18 | 5 | Positive |
| | Valine | 118.1 | 72 | 20 | 380 | 9 | 5 | Positive |
| | Valine | 118.1 | 55.1 | 20 | 380 | 23 | 5 | Positive |

| | | | | | | | | |
|---|---|---|---|---|---|---|---|---|
| | Proline | 116 | 70 | 20 | 380 | 15 | 5 | Positive |
| | Proline | 116 | 43.3 | 20 | 380 | 35 | 5 | Positive |
| | Serine | 106.1 | 60.2 | 20 | 380 | 12 | 5 | Positive |
| | Serine | 106 | 42.2 | 20 | 380 | 11 | 5 | Positive |
| | Alanin | 90 | 44.1 | 20 | 380 | 12 | 5 | Positive |
| | Glycine | 76.1 | 30.3 | 20 | 380 | 32 | 5 | Positive |
| | Glycine | 76.1 | 28.3 | 20 | 380 | 32 | 5 | Positive |
| **CoA-Esters** | B-Methylmalyl-CoA | 898.1 | 428.1 | 50 | 380 | 33 | 5 | Positive |
| | B-Methylmalyl-CoA | 898.1 | 391.1 | 50 | 380 | 39 | 5 | Positive |
| | Ethylmalonyl-CoA | 882.1 | 428 | 50 | 380 | 29 | 5 | Positive |
| | Ethylmalonyl-CoA | 882.1 | 331.2 | 50 | 380 | 41 | 5 | Positive |
| | Methylsuccinyl-CoA | 882 | 428 | 50 | 380 | 29 | 5 | Positive |
| | Methylsuccinyl-CoA | 882 | 375.1 | 50 | 380 | 33 | 5 | Positive |
| | Mesaconyl-CoA | 880.1 | 428 | 50 | 380 | 35 | 5 | Positive |
| | Mesaconyl-CoA | 880.1 | 373.1 | 50 | 380 | 25 | 5 | Positive |
| | Succinyl-CoA | 868.1 | 428.1 | 50 | 380 | 35 | 5 | Positive |
| | Methylmalonyl-CoA | 868.1 | 428 | 50 | 380 | 31 | 5 | Positive |
| | Succinyl-CoA | 868.1 | 361.1 | 50 | 380 | 35 | 5 | Positive |
| | Methylmalonyl-CoA | 868.1 | 317.1 | 50 | 380 | 41 | 5 | Positive |
| | Crotonyl-CoA | 836.1 | 428 | 50 | 380 | 26 | 5 | Positive |
| | Crotonyl-CoA | 836.1 | 329 | 50 | 380 | 33 | 5 | Positive |
| | Propionyl-CoA | 824.1 | 428 | 50 | 380 | 28 | 5 | Positive |
| | Propionyl-CoA | 824.1 | 317.1 | 50 | 380 | 31 | 5 | Positive |
| | Acetyl-CoA | 810.1 | 428 | 50 | 380 | 35 | 5 | Positive |
| | Acetyl-CoA | 810.1 | 302.2 | 50 | 380 | 35 | 5 | Positive |
| | CoA | 768.1 | 428 | 50 | 380 | 31 | 5 | Positive |
| | CoA | 768.1 | 261 | 50 | 380 | 31 | 5 | Positive |

**Table SI 5:** Compound specific MS Parameters, targeted labeling Analysis (free Acids)

| Analyte | Run | Time Segment | Precursor Ion [m/] | Precursor Ion [m/] | Dwell time [msec] | Fragmentor Voltage [V] | Collision Energy [eV] | Cell Accelerator Voltage [V] | Polarity |
|---|---|---|---|---|---|---|---|---|---|
| Glycolate [2.2] | 1 | 1 | 77 | 77 | 100 | 380 | 0 | 5 | Negative |
| Glycolate [2.1] | 1 | 1 | 77 | 48 | 100 | 380 | 9 | 5 | Negative |
| Glycolate [1.1] | 1 | 1 | 76 | 76 | 100 | 380 | 0 | 5 | Negative |
| Glycolate [1.1] | 1 | 1 | 76 | 48 | 100 | 380 | 9 | 5 | Negative |
| Glycolate [1.0] | 1 | 1 | 76 | 47 | 100 | 380 | 9 | 5 | Negative |
| Glycolate [0.0] | 1 | 1 | 75 | 75 | 100 | 380 | 0 | 5 | Negative |
| Glycolate [0.0] | 1 | 1 | 75 | 47 | 100 | 380 | 9 | 5 | Negative |
| Glycolate [1.1] | 1 | 1 | 74 | 46 | 100 | 380 | 8 | 5 | Negative |
| Glycolate [1.0] | 1 | 1 | 74 | 45 | 100 | 380 | 8 | 5 | Negative |
| Pyruvate [3.3] | 1 | 2 | 90 | 90 | 150 | 380 | 0 | 5 | Negative |
| Pyruvate [2.2] | 1 | 2 | 89 | 89 | 150 | 380 | 0 | 5 | Negative |
| Pyruvate [1.1] | 1 | 2 | 88 | 88 | 150 | 380 | 0 | 5 | Negative |
| Pyruvate [0.0] | 1 | 2 | 87 | 87 | 150 | 380 | 0 | 5 | Negative |
| Fumarate [4.3] | 1 | 3 | 119 | 74 | 100 | 380 | 4 | 5 | Negative |
| Fumarate [3.3] | 1 | 3 | 118 | 74 | 100 | 380 | 4 | 5 | Negative |
| Fumarate [3.2] | 1 | 3 | 118 | 73 | 100 | 380 | 4 | 5 | Negative |
| Fumarate [2.2] | 1 | 3 | 117 | 73 | 100 | 380 | 4 | 5 | Negative |
| Fumarate [2.1] | 1 | 3 | 117 | 72 | 100 | 380 | 4 | 5 | Negative |
| Fumarate [1.1] | 1 | 3 | 116 | 72 | 100 | 380 | 4 | 5 | Negative |
| Fumarate [1.0] | 1 | 3 | 116 | 71 | 100 | 380 | 4 | 5 | Negative |
| Fumarate [0.0] | 1 | 3 | 115 | 71 | 100 | 380 | 4 | 5 | Negative |
| Glyoxylate [2.2] | 2 | 1 | 75 | 75 | 120 | 380 | 0 | 5 | Negative |
| Glyoxylate [2.1] | 2 | 1 | 75 | 46 | 120 | 380 | 8 | 5 | Negative |
| Glyoxylate [1.1] | 2 | 1 | 74 | 74 | 120 | 380 | 0 | 5 | Negative |
| Glyoxylate [1.1] | 2 | 1 | 74 | 46 | 120 | 380 | 8 | 5 | Negative |
| Glyoxylate [1.0] | 2 | 1 | 74 | 45 | 120 | 380 | 8 | 5 | Negative |
| Glyoxylate [0.0] | 2 | 1 | 73 | 73 | 120 | 380 | 0 | 5 | Negative |
| Glyoxylate [0.0] | 2 | 1 | 73 | 45 | 120 | 380 | 8 | 5 | Negative |
| Malate [4.3] | 2 | 2 | 137 | 92 | 120 | 380 | 8 | 5 | Negative |
| Malate [3.3] | 2 | 2 | 136 | 92 | 120 | 380 | 8 | 5 | Negative |
| Malate [3.2] | 2 | 2 | 136 | 91 | 120 | 380 | 8 | 5 | Negative |
| Malate [2.2] | 2 | 2 | 135 | 91 | 120 | 380 | 8 | 5 | Negative |

| | | | | | | | | | |
|---|---|---|---|---|---|---|---|---|---|
| Malate [2.1] | 2 | 2 | 135 | 90 | 120 | 380 | 8 | 5 | Negative |
| Malate [1.1] | 2 | 2 | 134 | 90 | 120 | 380 | 8 | 5 | Negative |
| Malate [1.0] | 2 | 2 | 134 | 89 | 120 | 380 | 8 | 5 | Negative |
| Malate [0.0] | 2 | 2 | 133 | 89 | 120 | 380 | 8 | 5 | Negative |
| Succinate [4.3) | 2 | 3 | 121 | 76 | 120 | 380 | 9 | 5 | Negative |
| Succinate [3.3) | 2 | 3 | 120 | 76 | 120 | 380 | 9 | 5 | Negative |
| Succinate [3.2) | 2 | 3 | 120 | 75 | 120 | 380 | 9 | 5 | Negative |
| Succinate [2.2) | 2 | 3 | 119 | 75 | 120 | 380 | 9 | 5 | Negative |
| Succinate [2.1) | 2 | 3 | 119 | 74 | 120 | 380 | 9 | 5 | Negative |
| Succinate [1.1) | 2 | 3 | 118 | 74 | 120 | 380 | 9 | 5 | Negative |
| Succinate [1.0) | 2 | 3 | 118 | 73 | 120 | 380 | 9 | 5 | Negative |
| Succinate [0.0) | 2 | 3 | 117 | 73 | 120 | 380 | 9 | 5 | Negative |

**Table SI 6:** Ionisation Parameters

| Method | Instrument | Spray Voltage | Nozzle Voltage | Gas Temp. [° C] | Gas Flow [l/min] | Nebuliser pressure [psig] | Drying gas Temp [° C] | Drying gas Flow [l/min] |
| --- | --- | --- | --- | --- | --- | --- | --- | --- |
| Free Acids (targeted quantitative) | Agilent QQQ 6495 | 2000 | 500 | 260 | 10 | 35 | 100 | 13 |
| Free Acids (labeling) | Agilent QQQ 6495 | 2000 | 500 | 260 | 10 | 35 | 100 | 13 |
| Amino Acids (targeted quantitative) | Agilent QQQ 6495 | 2000 | 1000 | 250 | 12 | 60 | 100 | 11 |
| Amino Acids (labeling) | Agilent QTOF 6570 | 4000 | 500 | 250 | 12 | 60 | 100 | 11 |
| CoA-Esters (targeted quantitative) | Agilent QQQ 6495 | 3500 | 1500 | 300 | 11 | 20 | 100 | 11 |
| CoA-Esters (labeling) | Agilent QTOF 6570 | 4000 | 500 | 300 | 11 | 30 | 250 | 11 |

**Table SI 7:** IsoCor Parameters for Natural Isotope Abundance Correction

| Name | Neutral formula | $[M-H]^-$ | $[M-H]^-$ | $[M+H]^+$ formula | $[M+H]^+$ |
|---|---|---|---|---|---|
| **Fumarate** | C4H4O4 | C4H3O4 | 115.0037 | | |
| **Malate** | C4H6O5 | C4H5O5 | 133.0142 | | |
| **Succinate** | C4H6O4 | C4H5O4 | 117.0193 | | |
| **Pyruvate** | C3H4O3 | C3H3O3 | 87.0088 | | |
| **Glyoxylate** | C2H2O3 | C2HO3 | 72.9931 | | |
| **Glycolate** | C2H4O3 | C2H3O3 | 75.0088 | | |
| **Alanine** | C3H7NO2 | | | C3H8NO2 | 90.055 |
| **Arginine** | C6H14N4O2 | | | C6H15N4O2 | 175.119 |
| **Asparagine** | C4H8N2O3 | | | C4H9N2O3 | 133.0608 |
| **Aspartic acid** | C4H7NO4 | | | C4H8NO4 | 134.0448 |
| **Cysteine** | C3H7NO2S | | | C3H8NO2S | 122.027 |
| **Glutamic acid** | C5H9NO4 | | | C5H10NO4 | 148.0604 |
| **Glutamine** | C5H10N2O3 | | | C5H11N2O3 | 147.0764 |
| **Glycine** | C2H5NO2 | | | C2H6NO2 | 76.0393 |
| **Histidine** | C6H9N3O2 | | | C6H10N3O2 | 156.0768 |
| **Isoleucine** | C6H13NO2 | | | C6H14NO2 | 132.1019 |
| **Leucine** | C6H13NO2 | | | C6H14NO2 | 132.1019 |
| **Lysine** | C6H14N2O2 | | | C6H15N2O2 | 147.1128 |
| **Methionine** | C5H11NO2S | | | C5H12NO2S | 150.0583 |
| **Phenylalanine** | C9H11NO2 | | | C9H12NO2 | 166.0863 |
| **Proline** | C5H9NO2 | | | C5H10NO2 | 116.0706 |
| **Serine** | C3H7NO3 | | | C3H8NO3 | 106.0499 |
| **Threonine** | C4H9NO3 | | | C4H10NO3 | 120.0655 |
| **Tryptophan** | C11H12N2O2 | | | C11H13N2O2 | 205.0972 |
| **Tyrosine** | C9H11NO3 | | | C9H12NO3 | 182.0812 |
| **Valine** | C5H11NO2 | | | C5H12NO2 | 118.0863 |
| **Coenzyme A** | C21H36N7O16P3S | | | C21H37N7O16P3S | 768.1225 |
| **Acetyl-CoA** | C23H38N7O17P3S | | | C23H39N7O17P3S | 810.1331 |
| **Propionyl-CoA** | C24H40N7O17P3S | | | C24H41N7O17P3S | 824.1487 |
| **Methylmalonyl-**[illegible] | C25H40N7O19P3S | | | C25H41N7O19P3S | 868.1385 |
| **Succinyl-CoA** | C25H40N7O19P3S | | | C25H41N7O19P3S | 868.1385 |
| **Ethylmalonyl-CoA** | C26H42N7O19P3S | | | C26H43N7O19P3S | 882.1542 |
| **Crotonyl-CoA** | C25H40N7O17P3S | | | C25H41N7O17P3S | 836.1487 |
| **Mesaconyl-CoA** | C26H40N7O19P3S | | | C26H41N7O19P3S | 880.1385 |
